# Spatial uncertainty in tumor architecture shapes agent-based model predictions

**DOI:** 10.64898/2026.12.22.776253

**Authors:** Eric Cramer, Heber Lima da Rocha, Randy Heiland, Paul Macklin, Laura Heiser, Young Hwan Chang

## Abstract

Agent-based models (ABMs) of the tumor microenvironment generate spatiotemporal predictions that strongly depend upon their initial spatial arrangement of cells. Existing initialization methods either require a burn-in period to resolve artificial arrangements or treat a limited set of observed tissues as the only plausible starting conditions. We present tissueGenerator, a package that generates ensembles of tissue replicates from cell positions and phenotypes measured by multiplexed tissue imaging. Replicates preserve source-derived cell density, composition, and local cell–cell contacts on a learned neighbor graph while allowing larger-scale architecture to vary. Across 40 multiplexed ion beam imaging fields and 450 imaging mass cytometry cores, replicates preserved two published spatial biomarkers more accurately than composition-based controls. When used to initialize a tumor–immune ABM, they preserved CD8 T cell–tumor contact levels that random placement often overestimated and revealed variation in predicted cytotoxic interactions and tumor burden. By generating alternative initial conditions from a single image, tissueGenerator enables assessment of spatial uncertainty in ABM predictions.

## Introduction

Cancer patient digital twins (CPDTs) aim to support personalized treatment by integrating multiple sources of patient data into a self-updating predictive model^1^. Mechanistic multiscale models can contribute interpretable predictions by representing molecular and cellular interactions among cancer cells, immune cells, and other components of the tumor microenvironment (TME)^3^. Agent-based models (ABMs) are one such approach, simulating the growth, death, movement, and interaction of individual cells in a simulated environment^4–6^.

Simulations with ABMs require initial conditions that specify cell positions and types; these choices can affect outputs before the modeled biology has had time to act^7^. Random placement creates an artificial tissue that must mechanically relax during a burn-in period towards a biophysically self-consistent state^8,9^. Arrangements constructed by hand may better approximate biological structures but can still introduce artifacts^7^. Initializing from a single multiplexed image preserves observed tissue structure^7^, but then biases predictions based upon this one sample rather than considering other plausible initial arrangements. These approaches do not provide a principled and systematic method to quantify uncertainty arising from alternative spatial arrangements consistent with a measured sample. Since an image captures only one arrangement of a changing tissue, it is difficult to separate sensitivity to that arrangement from the biological effects investigated with a model, which hinders the uncertainty quantification important to the development of digital twins^10^.

Quantifying this uncertainty requires tissue ensembles that preserve interaction-relevant local structure while varying plausible larger-scale arrangements. Existing spatial models address related problems but do not directly provide these ABM-ready ensembles. Purely statistical models such as Gibbs point processes simulate a fitted interaction model^11,12^ but struggle to sample high-density packings or preserve exact cell-type counts. Common spatial-omics null models permute labels on fixed cell positions^13,14^, leaving observed geometry unchanged. Algorithmic generators use random sphere packing and graph-coloring to synthesize tissues for power analysis^15^, but assume uniform spatial density rather than conditioning on an observed tumor architecture. Deep learning methods can generate point distributions resembling tissue nuclei^16,17^, but require large training datasets, may not generalize to new inputs, and do not enforce exact physical or contact constraints. These limitations motivate a generator of source-constrained initial conditions for estimating spatial uncertainty in ABMs.

We developed tissueGenerator^18^ to generate these data-constrained ensembles. Given a single tissue image, the package estimates spatial density and cell-type composition and samples new cell positions. It then adjusts cell positions to approximate source-derived neighbor spacing. Cell types are assigned to match local composition and contacts on a neighbor graph. The graph’s interaction distance, the center distance below which two cells count as neighbors, is learned from the source tissue. tissueGenerator requires only one reference tissue and no training dataset. Generated replicate tissues reproduce the proportions of cell types from their source tissue. Their cell count is set by the source’s density over a newly sampled layout, and every cell position is newly generated. The output can be used directly as an initial condition for ABM frameworks such as PhysiCell^19^.

We evaluated whether tissueGenerator preserved biologically relevant local structure, allowed larger-scale variation, and revealed uncertainty in ABM outputs. We tested these requirements with synthetic patterns and two triple-negative breast cancer cohorts imaged on different multiplexed imaging platforms. We then used the replicates as initial conditions for a published agent-based model of tumor–immune interactions^20^. Replicates preserved patient-specific local structure and recapitulated two published biomarkers while their global arrangement varied. During simulation, replicate tissues maintained the tissue’s level of contact between CD8 T cells and tumor cells, which random placement overestimated. By varying initial arrangements, these ensembles revealed uncertainty in predicted tumor burden and CD8 T cell–tumor interactions that a single initialization would miss.

## Results

### Replicates reproduce the local contacts of synthetic tissues and leave global patterns free to vary

tissueGenerator generates each replicate from a segmented, phenotyped tissue region in five steps (Fig. 1a). First, a density model identifies regions of differing cellular density, such as tumor nests, stroma, and empty space. Second, the model samples a new arrangement of these regions while preserving their areas and characteristic patch sizes. Third, cells are placed sequentially in the sampled layout, with radii drawn from the source distribution and total cell count determined by the fitted density. Fourth, small positional adjustments bring neighboring-cell distances closer to those in the source. Fifth, simulated annealing swaps cell-type labels to reproduce the source’s composition and local cell-type neighborhoods, including the fraction of possible cell-type pairs that are neighbors. These neighborhoods are defined by a graph connecting cells whose center-to-center distance is within a factor *f* of their combined radii, with *f* estimated from the source tissue (Methods). Repeating steps two through five produces an ensemble that preserves local composition and cell–cell contacts while allowing larger-scale tissue architecture to vary.

To test whether matching recovers known structure, we generated synthetic tissues using seven different labeled point process algorithms and three generic cell types labeled A, B, and C. The seven processes included a randomly packed scaffold with independent random labels; three Potts models with weak (*J* = 0.5), strong (*J* = 1.5) and repulsive (*J* = −1.0) coupling between neighboring labels; a segregated disc of one type; a linear gradient of cell type composition; and a randomly packed scaffold with independent random labels where one label represents a rare cell type (90% A, 7% B and 3% C). Each tissue held 556 to 700 cells of the three types in a 300 × 300 µm window. For each labeled point process, we created five synthetic tissues as targets and then used the tissueGenerator to generate 50 replicates per target for 1,750 replicates in total.

Replicates preserved target cell counts and cell-type proportions exactly, while pair fractions were reproduced with modest error. Across the seven processes, the mean of the five target-level median relative errors ranged from 0.8% for random labeling to 9.5% for the segregated disc (overall mean, 3.8%; Fig. 1b). Of 210 target pair fractions, 160 (76%) fell within the central 90% interval of their replicates (Fig. 1c). Coverage was complete for random labeling (30/30) but lowest for the linear gradient that spanned the 300 µm window (9/30), showing that local pair fractions alone do not fully constrain tissue-wide gradients. In the segregated-disc process, the A–C pair fraction fell outside the interval for all five targets (median relative error, 38%). Thus, tissueGenerator reproduces selected local interactions while permitting larger-scale architecture to differ from the source.

Larger-scale tissue arrangements varied across replicates unless explicitly constrained by the density model. We quantified this variation using held-out spatial statistics, including 10-nearest-neighbor composition and cross-type L functions at increasing distances, that were not included in the annealing objective (Table 1). Replicates of the segregated disc differed from the source in 34 of 45 statistics, with a mean absolute bias of 2.5 reference-tissue standard deviations (Supplementary Figs. 1, 2). In contrast, linear-gradient replicates differed in only 8 of 45 statistics (mean absolute bias 0.62), consistent with the density model’s explicit representation of planar trends (Methods). The remaining five processes differed in 11–23 statistics, with mean absolute biases of 0.67–1.09. Cell positions across replicates were also distinct, as pairs of replicates generated from the same target tissue shared 19.4–20.6% of positions within 3 µm, comparable to the 20.0–20.9% shared by independent reference tissues (Supplementary Fig. 3). Together, these results demonstrate that tissueGenerator preserves constrained local structure while allowing larger-scale tissue architecture and individual cell positions to vary.

**Figure 1.**
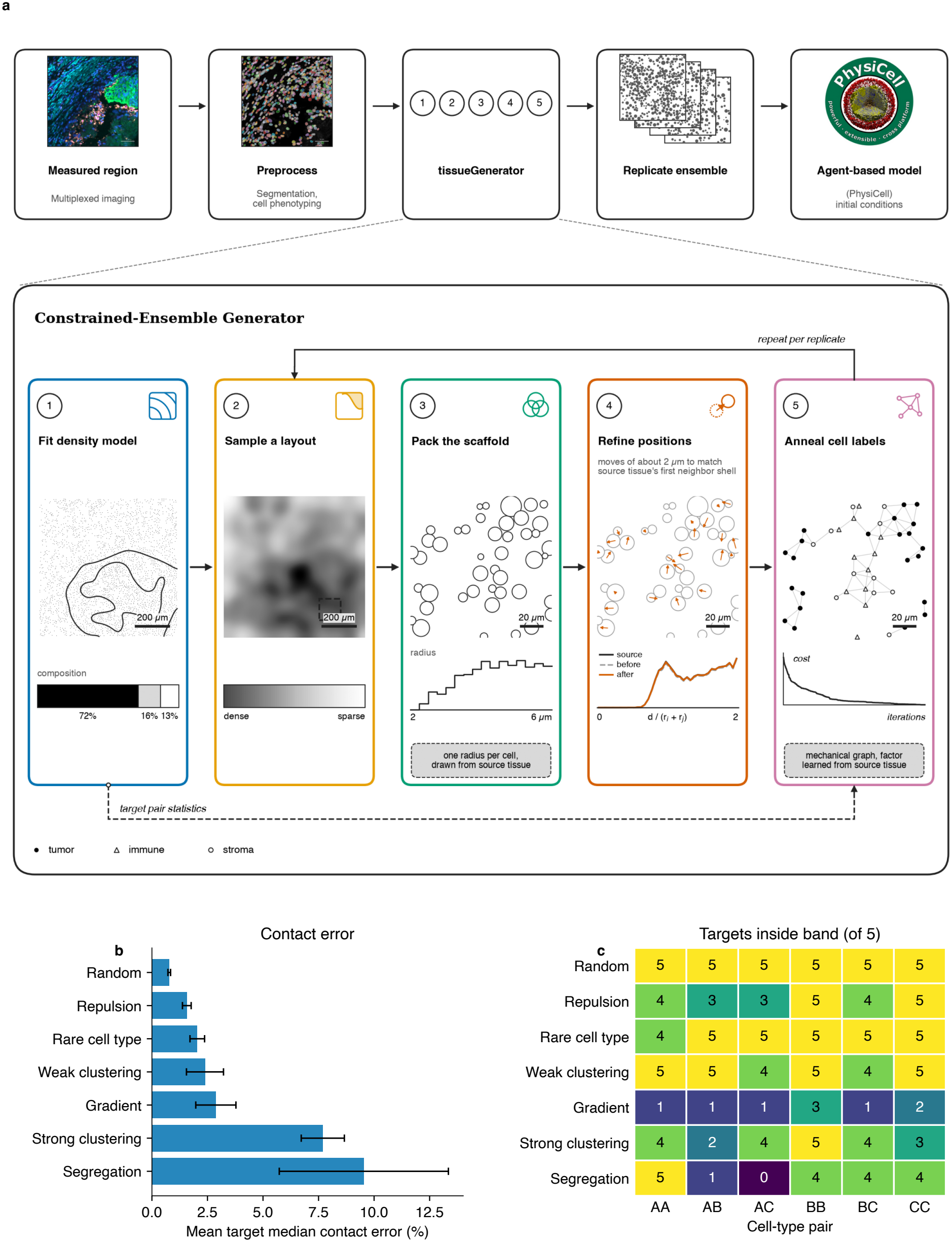
tissueGenerator generates new tissues that retain selected local features. (a) A measured region is segmented and phenotyped. tissueGenerator fits a density model to it (1), samples a new layout (2), packs cells with radii drawn from the source region (3), refines their positions toward the source’s spacing between neighboring cells (4), and anneals cell-type labels on the learned neighbor graph (5). Steps 2 to 5 repeat for every replicate. (b) Relative error in pairwise neighbor fractions for seven synthetic processes, on a neighbor graph with a fixed factor of 1.5. Each bar is the mean of five target-level medians over 50 replicates; whiskers show ±1 standard error across targets. (c) Number of the five targets whose observed pair fraction fell inside the central 90% band of its 50 replicates, for each cell-type pair.

### Replicates preserve patient-specific local architecture beyond what composition explains

We next evaluated local architectural fidelity in two independent multiplexed imaging cohorts of triple-negative breast cancer. The first, published by Keren et al.^21^, includes 40 fields of view (FOVs) taken from surgical resections and imaged with multiplexed ion-beam imaging. The second, published by Meyer et al.^22^, includes 450 tissue microarray cores from biopsies of 215 patients analyzed by imaging mass cytometry (Fig. 2a)^21,22^. Both datasets identified tumor, immune, and stromal cell types, assigning phenotype labels to cells along with their locations within tissue (Methods).

We generated 30 replicates with tissueGenerator for each of 40 Keren fields and 450 Meyer cores. The FOVs from Keren were square, while the FOVs from Meyer were round, so we used the largest square inscribed within each Meyer core. We constrained replicates using each region’s spatial density, cell-type proportions, local composition, and pair fractions on the learned neighbor graph. Figure 2b shows an example FOV from Keren (region 8) beside two of its 30 replicates. Replicate cell counts were within a median of 10 cells of the source in Keren and 4 cells in Meyer, and cell-type proportions matched the source to within 0.003 in both cohorts. The relative error in pair fractions, weighted by each pair’s number of contacts in the source and averaged over regions, was 10% in Keren and 12% in Meyer. The error depended on how common a pairing was, a function of rare cell types typically defined as cell populations that comprise less than 1% of all profiled cells in a data set^23^. We found this definition of rare pairing equated to a pair of cell types with a median of fewer than 20 contacts per source region in our data. Rare pairings averaged 82% relative error in Keren (7 pairs) and 65% in Meyer (15 pairs). Common pairings such as Tumor–Tumor averaged 7% error in Keren and 14% error in Meyer (Supplementary Figs. 4, 5). For rare pairings, even a few mismatched contacts can produce large relative errors, highlighting the need for measures robust to rare cell type interactions.

Replicates also preserved neighborhood size and physical contacts. Replicate cells had a median of 0.97 (Keren) and 0.96 (Meyer) times as many neighbors on the generated graph as cells in the source sample (Supplementary Figs. 6, 7). Because graph neighbors do not necessarily touch, we evaluated physical contacts separately using cohort-calibrated rules (Methods). Median contact accuracy was 0.888 in Keren and 0.894 in Meyer (Supplementary Fig. 8). These scores indicate that absolute differences in contact counts per cell, summed over cell-type pairs, amounted to about 11% of the source total.

Replicates retained source-specific local organization beyond what cell-type composition alone explains. Each source region had a distinct cell-type composition, which its replicates copied, allowing proportions alone to identify the source perfectly in both cohorts (AUC 1.000; Supplementary Fig. 9a). We therefore excluded proportions from the spatial comparison, and measured source specificity by a distance-based AUC calculated from standardized spatial features (Methods). Because composition also influences spatial features, we compared tissueGenerator with two controls that preserved exact composition while disrupting spatial organization: randomly placing the region’s cells, and shuffling cell-type labels on each replicate’s positions. Using pair fractions and 10-nearest-neighbor composition, tissueGenerator reached an AUC of 0.851 (95% CI 0.810 to 0.901) in Keren and 0.879 (0.858 to 0.899) in Meyer, compared with 0.744 to 0.751 and 0.776 to 0.781 for each control method (in Keren and Meyer respectively) (Fig. 2c). tissueGenerator exceeded each control by 0.097 to 0.108, with statistical support in every comparison (paired patient-level bootstrap, Holm-adjusted *p* = 0.008). The two controls differed in AUC by less than 0.01, suggesting that annealed cell-type labels from tissueGenerator contribute to source specificity beyond density-aware packing for these local features.

Replicates also retained source specificity at larger spatial scales, although it was weaker than for local features. We measured organization at 40 to 80 µm using Ripley’s cross-type *L* functions, which count the cells of one type within a given distance of cells of another type, relative to the count expected if both types were spread uniformly over the window^24^. In these features, replicates from tissueGenerator reached an AUC of 0.698 (95% CI 0.650 to 0.753) in Keren and 0.692 (0.678 to 0.706) in Meyer. The random-placement and shuffled-label controls stayed near chance (an AUC of 0.5) with AUCs of 0.530 to 0.547 across both cohorts. tissueGenerator exceeded both controls by 0.151 to 0.168 in AUC (paired patient-level bootstrap, Holm-adjusted *p* = 0.008). Because shuffled labels preserve replicate positions, their near-chance AUC suggests that density-aware packing alone does not account for source specificity at this scale. The standardized distances from replicates to their source showed the same advantage over both controls for local and larger-scale features (Supplementary Fig. 9b).

Individual spatial features could still differ from the values of their source tissue by more than the amount of variation among replicates. We assessed this agreement by asking whether each observed feature fell within the central 95% range of its region’s 30 replicates. This range contained 46% of source pair-fraction measurements in Keren and 62% in Meyer. For cross-type *L* at 20 µm, the corresponding values were 44% and 57% (Supplementary Table 1). Thus, discrepancies in individual contact and clustering measurements often exceeded the variation among replicates.

Within tumors, replicates remained closer to their source core than to another core of the same patient. Among 211 Meyer patients with multiple cores, the median standardized distance from a replicate to its source core was 4.11 for local features. Distances to another core of the same patient and another patient’s core were 7.87 and 10.64, respectively. The same ordering held for cross-type *L* at 40 to 80 µm, with distances of 7.12, 8.64 and 9.62 (Fig. 2d). All six paired comparisons differed, with Holm-adjusted *p* ≤ 4.5 × 10^−6^. These results suggest that though tissueGenerator replicates balance differences from source tissue with spatial organization specific to regions within a tumor.

Ensembles also preserved differences in spatial organization between cores of the same tumor. Across these patients, distances between ensemble averages retained a median of 0.91 of the distance between source cores for local features and 0.65 for larger-scale features. Ensemble distances tracked source distances across patients, with Spearman *ρ* = 0.67 locally and 0.59 at larger scales, both *p* < 0.001. The association between local source distances and ensemble distances persisted after accounting for differences in cell-type composition, with partial *ρ* = 0.63 (Supplementary Fig. 10; Supplementary Table 2; Extended Method 2). Thus, ensembles preserved regional heterogeneity in local cell organization beyond composition, but attenuated differences at larger scales.

**Figure 2.**
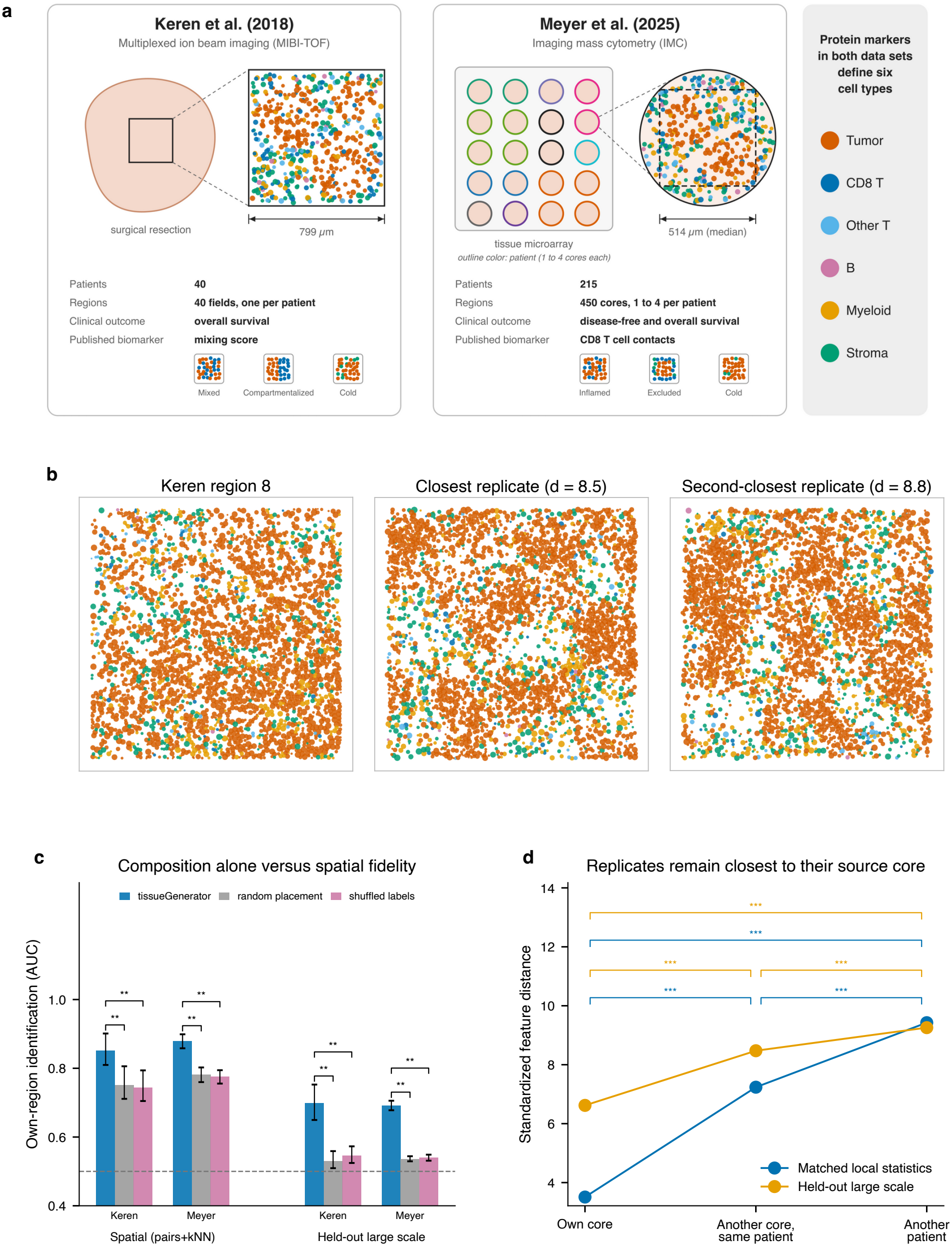
Replicates preserve patient-specific local structure while varying larger-scale architecture. (a) The Keren and Meyer cohorts and their published tumor–immune classes. Outline colors identify patients in the Meyer core schematic. Cell-type colors apply throughout. (b) Keren region 8 and its two closest replicates among 30. Each point is one cell; *d* is the standardized feature distance to the source. (c) Source-region identification AUC for tissueGenerator, random placement, and shuffled labels, using local features (pair fractions and 10-nearest-neighbor composition) or cross-type *L* at 40 to 80 µm. Whiskers show 95% patient-level bootstrap confidence intervals; the dashed line marks chance. (d) Median standardized distance from Meyer replicates to their source core, to another core of the same patient, and to another patient’s core, for 211 patients with multiple cores. Blue, local features; orange, larger-scale features. Brackets show Holm-adjusted *p* values: * *p* < 0.05, ** *p* < 0.01, *** *p* < 0.001; ns, not significant.

### Matching neighbor fractions improves fidelity without consistently reducing ensemble diversity

We asked whether matching source neighbor fractions improves fidelity at the cost of variation among replicates. We compared 30 composition- and neighbor-fraction-matched replicates with 30 controls whose cell-type labels were randomly permuted on the same density-aware geometry (neighbor graph). Both ensembles had identical cell-type composition but only the matched ensemble reproduced source neighbor fractions. We quantified ensemble spread as the mean standardized distance between replicates and fidelity as their mean distance to the source (Methods). Neighbor-fraction matching improved fidelity. For proportions and pair fractions, the median distance to the source across patients was 7.99 for tissueGenerator replicates and 11.25 for randomly labeled replicates. tissueGenerator replicates were closer to their source tissues in 252 of the 255 patients across both cohorts (paired Wilcoxon test, Holm-adjusted *p* < 0.001; Fig. 3b). Matching did not consistently reduce ensemble spread. The median ratio of tissueGenerator spread to randomly labeled spread across patients was 1.07 in Keren and 0.86 in Meyer (where a ratio of 1 means equal spread)(Fig. 3a).

We next examined held-out spatial statistics not used during optimization. These included 10-nearest-neighbor composition and cross-type *L* functions, which describe the composition of each cell’s neighborhood and the clustering of cell types over set distances. Neighbor-fraction matching improved agreement with the source even for these held-out features. Across patients, the median distance to the source was 28.3 for randomly labeled replicates and 21.5 for tissueGenerator replicates. For held-out statistics, matched replicates were more dispersed than randomly labeled controls. The median ratio of tissueGenerator spread to randomly labeled spread across patients was 1.27 in Keren and 1.10 in Meyer (paired Wilcoxon test, Holm-adjusted *p* < 0.001). Thus, local matching improved agreement with the source without uniformly suppressing variation in other spatial features.

We compared variation between cores from the same tumor with spread among generated configurations. Because cores can differ in composition, this provides a biological reference rather than a measure of spatial variation at fixed composition. We found that among 211 Meyer patients with multiple cores, spread between source cores exceeded spread among generated configurations in 209 patients for matched statistics, with a median ratio of 1.72 (Fig. 3c).

We next characterized variation among replicates generated under identical constraints. We analyzed held-out measurements from 500 replicates of Keren region 8 using principal component analysis. The first principal component (PC1) explained 16% of variation in held-out statistics. Figure 3d illustrates the selection procedure, and Figure 3e shows replicates at the 5th and 95th percentiles of PC1 beside the source tissue. We compared the two selected replicates with the cross-type *L* function of Other T cells around CD8 T cells at a radius of 30 µm. This function counts the Other T cells within 30 µm of each CD8 T cell, relative to the count expected if both cell types were spread uniformly over the window (Methods). Under uniform spreading, *L* equals the radius, 30 µm. Larger values show that more Other T cells lie near CD8 T cells than uniform spreading would give. *L* was 64.0 µm in the source tissue, 44.5 µm in the replicate at the 5th percentile of PC1, and 79.7 µm in the replicate at the 95th percentile. Both replicates therefore placed Other T cells near CD8 T cells more often than uniform spreading would, but to different degrees. The tissueGenerator could thus generate replicates with the same composition and neighbor-fraction constraints, but with targeted variation in immune-cell clustering patterns.

Ensembles were not always centered on source measurements. For each held-out statistic, we expressed the difference between the replicate mean and source value in standard deviations across source regions (Fig. 3f, g). The largest differences were in the clustering of stromal cells in Keren and of myeloid cells in Meyer, measured by Ripley’s L function at 10 µm. Across regions, the replicate mean of stromal clustering was a median 0.74 standard deviations below the source value in Keren. The replicate mean of myeloid clustering was a median 0.67 standard deviations below the source value in Meyer. These biases indicate that tight stromal and myeloid clusters are reproduced less faithfully than other features and that ensemble means may differ systematically from the source.

**Figure 3.**
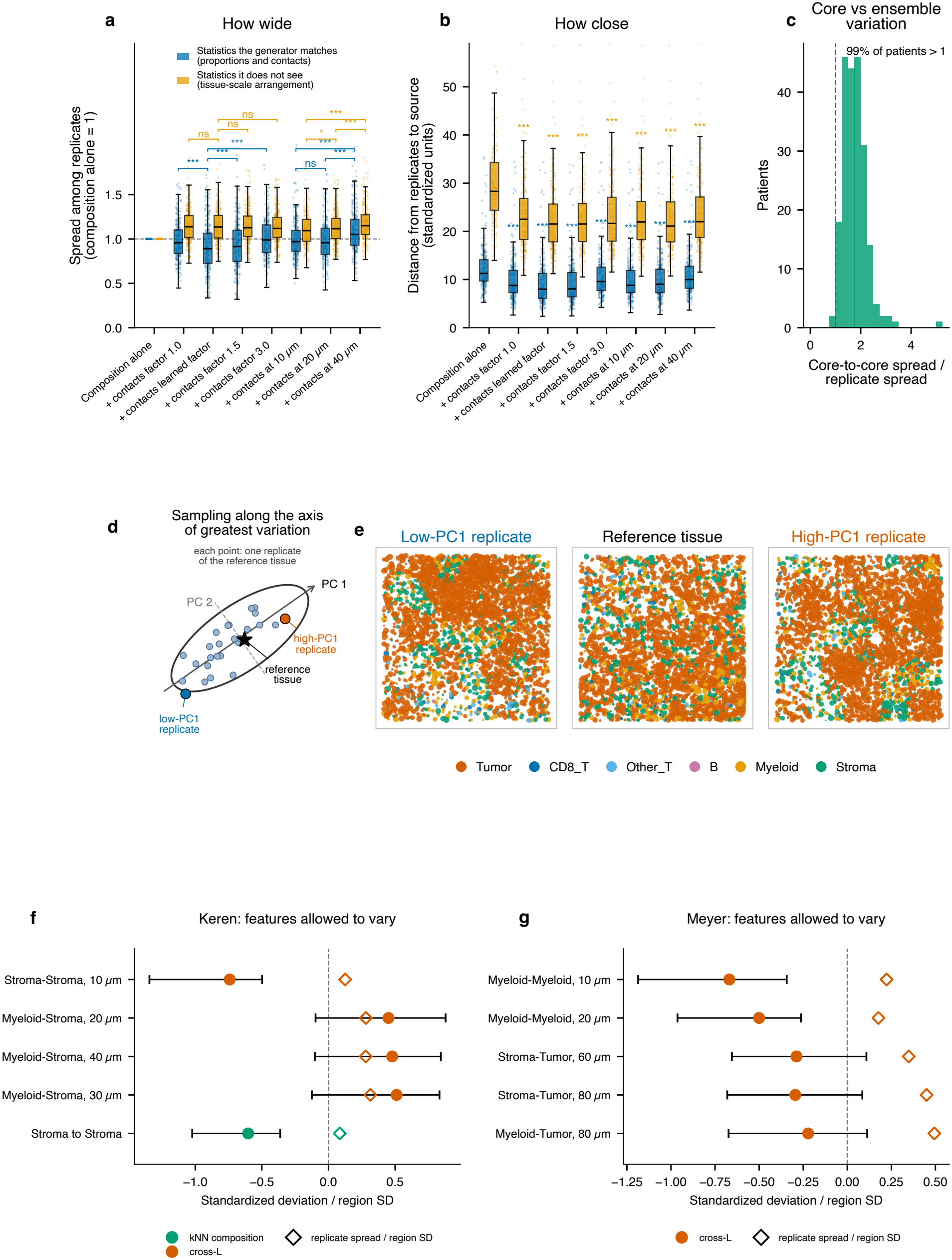
Ensemble spread and distance to the source. (a) Spread of matched replicates divided by the spread of randomly labeled replicates, per patient, for each neighbor graph. Boxes show quartiles, whiskers extend to 1.5 times the interquartile range, and points are patients. The dashed line marks a ratio of 1. (b) Standardized distance from replicates to the source, per patient, for the same sets and features. In (a) and (b), stars give Holm-adjusted paired Wilcoxon tests against the randomly labeled replicates: * *p* < 0.05, ** *p* < 0.01, *** *p* < 0.001; ns, not significant. (c) Core-to-core spread divided by pooled replicate spread for 211 Meyer patients, in proportions and pair fractions. The dashed line marks equal spread. (d) Selection of replicates along the first principal component (PC1) of held-out statistics for Keren region 8. (e) Keren region 8 between its replicates at the 5th and 95th percentiles of PC1. (f, g) The five held-out statistics with the largest median deviation of the replicate mean from the source in Keren and Meyer, respectively. Circles, median signed deviation; bars, interquartile range across regions; diamonds, median replicate standard deviation. Both are in units of the statistic’s standard deviation across source regions.

### Replicates preserve two published tumor–immune biomarkers and an adjusted survival association

We next tested whether alternative tissue arrangements preserved biologically meaningful patterns of immune access to tumor cells. We evaluated replicates with the spatial cell-cell interaction-derived biomarker published by the authors of each cohort^21,22^. Neither biomarker was included in the optimization process of tissueGenerator, making this a test of whether the generated arrangements preserve the tumor–immune organization summarized by those biomarkers.

Replicates preserved between-region differences in tumor–immune mixing and usually retained Keren architecture classes, termed the mixing score by Keren et al. The mixing score measures the fraction of immune-involving contacts that connect immune and tumor cells. Together with immune-cell abundance, it distinguishes cold tissues from tissues with compartmentalized or mixed tumor–immune organization. Median replicate scores closely tracked source scores across 40 regions, with Pearson *r* = 0.98, but exceeded them in 34 regions by a median of 0.034 (Fig. 4a). This upward shift rarely changed the broader classification. Replicate classes agreed with source contact-based classes in 1,129 of 1,200 assignments, and the most common replicate class matched the source in 38 of 40 regions (Fig. 4b). All disagreements occurred between compartmentalized and mixed classes, indicating that generation mainly altered the classification of tumor–immune mixing rather than confusing immune-poor and immune-rich architectures. Keren overall-survival curves for the published classes and modal replicate-derived classes are shown in Supplementary Fig. 11.

Replicates also preserved the Meyer et al. biomarker based on CD8 T cell infiltration into tumor neighborhoods. Meyer et al classify CD8 T cells as infiltrating if they were in contact with at least three tumor neighbors, or bystanding if they were only in contact with one or two tumor cells. The authors pooled counts of each type of CD8 T cell across each patient’s cores to define cold, excluded and inflamed groups (Methods). To generate rectangular replicates, we cropped each tissue microarray core to its largest inscribed square. We re-calculated the Meyer classification scores on the cropped squares and found that cropping changed the group classification for 28 of 215 patients. Against these re-measured-square groups, generated replicate tissues agreed in 5,610 of 6,450 assignments (Fig. 4c). Disagreements occurred between cold and excluded or excluded and inflamed, but never between cold and inflamed. Thus, alternative arrangements usually retained the broad pattern of CD8 T cell access to tumor cells observed in the analyzed tissue windows.

Inflamed patients had fewer disease-free survival events than cold or excluded patients, an association retained when groups were assigned from tissueGenerator replicates. In an analysis of 154 patients with complete data, we compared inflamed patients with the combined group of cold and excluded patients, adjusting for age, grade and tumor stage (Fig. 4d). Refitting this model to the published patient groups gave a hazard ratio of 0.23 (95% confidence interval 0.093 to 0.57). For the inscribed square regions (crops) we used as input to the tissueGenerator, the hazard ratio was 0.32 (95% confidence interval 0.13 to 0.79). Across the 30 replicate sets, the median hazard ratio was 0.27, with hazard ratios ranging from 0.22 to 0.36 (and all 30 fits had *p* < 0.05). Thus, tissueGenerator replicates preserved the adjusted disease-free survival association, even though the arrangements of cells used to assign patients to their prognostic groups varied.

We also compared unadjusted survival across all three groups. For each grouping, we drew Kaplan–Meier curves for the cold, excluded and inflamed patients and compared the three curves with a log-rank test (Fig. 4e, f). We evaluated published groups, source-square groups (crops), and groups assigned from each of 30 replicate sets. The replicate-derived curves kept the published ordering, with inflamed patients having the highest disease-free survival, but the three curves lay closer together. The three-group log-rank *p* value for disease-free survival was 0.027 for the groups published by Meyer et al. and 0.080 for the groups assigned from the source squares. Across the groups assigned from the 30 replicate sets, the median *p* value was 0.14, and only 1 of the 30 sets gave *p* < 0.05. Group separation weakened after restricting analysis to square windows and weakened further across replicate classifications. The pooled curves in Fig. 4e, f reuse each patient’s observed outcome under alternative group assignments (since we do not have new survival outcomes). In summary, tissueGenerator replicates preserved the adjusted disease-free survival association, and trended towards reproducing the unadjusted three-group separation, but not to the level of statistical significance.

**Figure 4.**
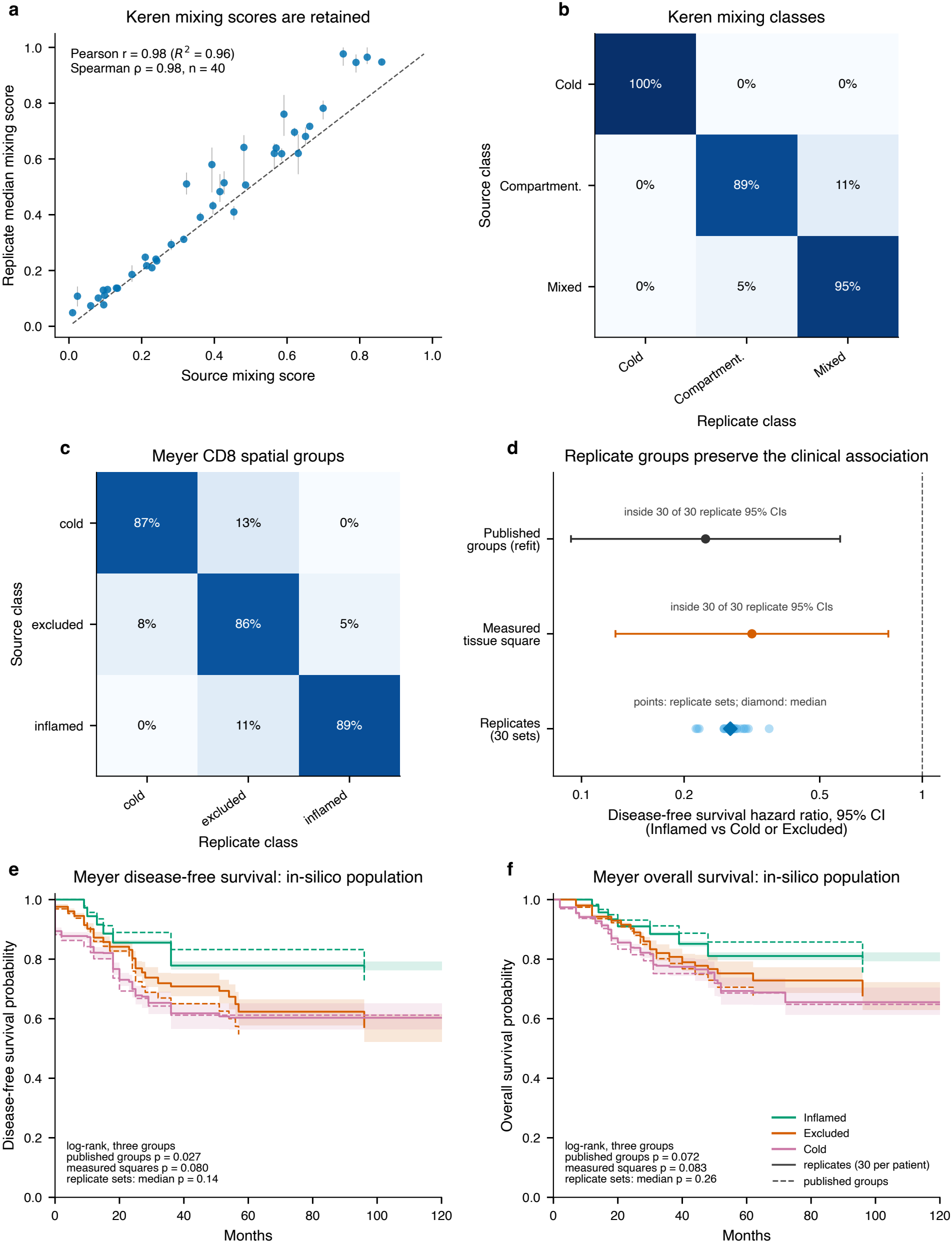
Spatial biomarkers and survival comparisons. (a) Median replicate mixing score against source score for 40 Keren regions. Whiskers show the 2.5th to 97.5th percentiles of 30 replicates; the dashed line marks equality. (b, c) Source-versus-replicate classifications for Keren architecture classes and Meyer CD8 spatial groups. (d) Adjusted disease-free survival hazard ratios for inflamed versus cold or excluded Meyer patients. (e, f) Meyer disease-free and overall survival curves. Dashed lines show published groups; solid lines show pooled replicate-derived assignments. Shading spans the 5th to 95th percentiles of the 30 replicate-set curves. Green, orange and pink identify inflamed, excluded and cold groups, respectively. Survival procedures are described in Extended Method 3.

### Tissue-constrained ensembles reveal uncertainty from initial cell arrangements in tumor–immune simulations

The biomarker analyses showed that replicates generally retained the source tissue’s pattern of immune-cell access to tumor cells. We next asked how alternative arrangements with similar local organization affected a tumor–immune model’s predictions. We took a previously published and validated agent-based model of tumor-immune interactions that describes T cell cytotoxicity and how it may be modulated through macrophage interaction^20^. For 18 patients across both cohorts, we initialized the model with randomly placed cells, the clinical tissue samples from the Keren and Meyer data sets, or ensembles of tissue replicates generated from the clinical samples using the tissueGenerator. We repeated simulations of the clinical tissue with different random seeds to measure variation from model randomness alone. We then varied the initial arrangement using the replicates. This comparison controls for intrinsic model stochasticity and let us quantify how much additional prediction variability came from rearranging cells while preserving selected features of the source.

Uniform placement, in which cells are placed uniformly at random across the window and given the source’s cell-type labels, often gave CD8 T cells more opportunities to reach tumor cells than the measured tissue did. In this model, effector T cells kill tumor cells upon contact, so the proportion of living tumor cells within contact distance of an effector T cell measures access to potential targets^20^. Among the 18 patient samples, three did not exhibit CD8-tumor cell contact, leaving 15 samples to investigate this relationship. At the start of simulation, uniform placement raised that proportion of CD8-tumor cell interaction above the measured tissue in 13 of the 15 patient samples that had CD8-tumor cell contact present (Fig. 5a, b). In Meyer, the median proportion across patients increased from 3.3% in the measured tissue to 10.7% under uniform placement. In Keren, it increased from 1.6% to 2.3%. These differences suggest uniform placement exposed more living tumor cells to possible immune attack before the model’s dynamics began. tissueGenerator replicates instead reproduced the source’s starting contact level more closely, with median absolute differences of 0.07 percentage points in Keren and 0.46 in Meyer. Over 72 hours, the contact trajectory of replicate-started runs also stayed closer to the measured-tissue trajectory than the trajectory of uniform-placement runs did. Replicates were closer in 12 of the 15 patients in which any CD8-tumor cell contact occurred. The difference was significant in 11 of 15 patients (Mann–Whitney test, Holm-adjusted *p* < 0.05, one sample per initial configuration; Fig. 5c, d; Supplementary Fig. 12), with replicates of 10 patients closer than uniform placement and 1 patient further. Preserving source spatial relationships therefore helped maintain the model’s opportunities for tumor–immune interaction as the simulation progressed.

Different source-conditioned arrangements nevertheless produced different predictions of how many tumor cells remained alive. At 24 hours, we divided the variance in tumor burden across replicate-started runs by the variance across runs of the measured tissue that differed only in model seed. The median of this ratio across patients was 17.2 in Keren and 2.5 in Meyer (Supplementary Fig. 13). Thus, changing the starting arrangement added prediction variability beyond what different random seeds revealed at fixed cell positions. The configuration component accounted for a median 95% of the variance in tumor burden in Keren, 71% in Meyer, and 90% overall at 24 hours (Supplementary Fig. 14). Repeating simulations of one tissue image would therefore miss an important source of uncertainty in both cohorts.

**Figure 5.**
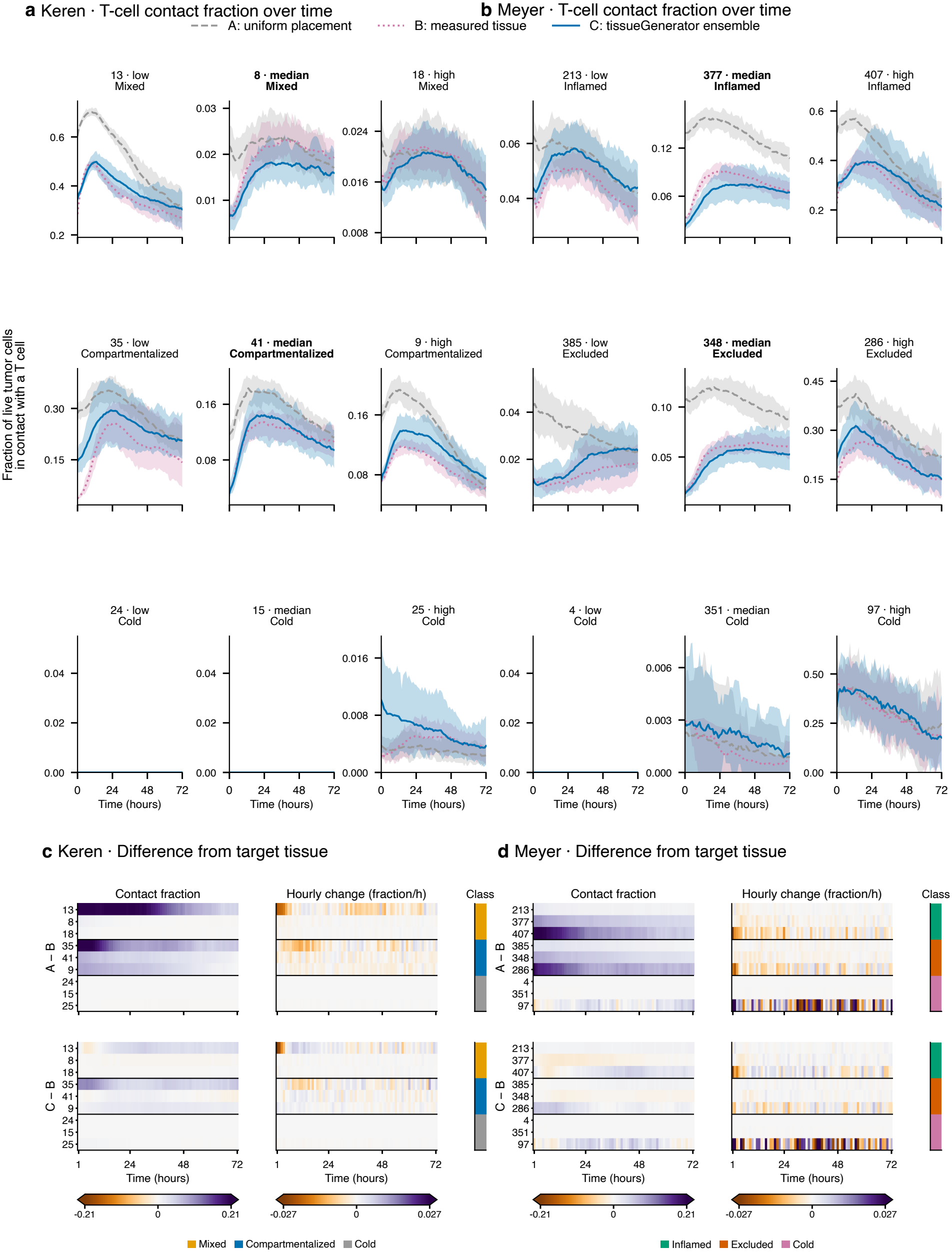
CD8–tumor contact trajectories under alternative initial cell arrangements. Gray dashed, pink dotted and blue solid lines identify uniform placement (A), measured tissue (B) and tissueGenerator ensembles (C), respectively. (a, b) Proportion of live tumor cells within contact distance of an effector CD8 T cell over 72 hours for nine Keren patients and nine Meyer samples. (c, d) Differences between uniform placement (A-B) and tissueGenerator (C-B) from the measured-tissue mean for Keren and Meyer data sets. Left heatmaps compare contact proportions, and right heatmaps compare hourly changes. Class strips identify Keren mixed, compartmentalized and cold groups in orange, blue and gray, and Meyer inflamed, excluded and cold groups in green, vermillion and purple.

## Discussion

The tissueGenerator provides a data-constrained way to pass uncertainty from variable tissue architecture through an ABM. Starting from a single reference region, it generates alternative cell arrangements that retain composition and selected local relationships while varying larger-scale organization. Across two independent triple-negative breast cancer cohorts, generated tissue replicates preserved patient-specific spatial structure and published measures of tumor–immune architecture associated with clinical outcome. In an ABM of tumor and immune cell interactions, these arrangements generally preserved the clinical tissue sample’s CD8–tumor contact trajectories and revealed prediction variability beyond repeated simulations of the single source image. These findings connect uncertainty in initial cell organization to the interactions and outcomes that an agent-based model predicts.

The value of a generated tissue ensemble lies in the balance between what it preserves and what it allows to vary. Matching neighbor fractions centered each ensemble on the source’s local contacts without narrowing it, and immune-cell clustering over tens to hundreds of micrometers remained free to vary. tissueGenerator replicates also retained more source-specific organization than randomized controls with the same composition but disrupted spatial relationships, showing that local contacts contribute to tissue identity beyond cell-type abundance. A single image records one arrangement of cells and compartments, without establishing that arrangement as the only plausible starting point. tissueGenerator represents the unresolved organization through an ensemble, allowing modelers to test alternative arrangements consistent with selected measurements.

This design has practical advantages for ABM initialization. The method works directly from a single observed region, without requiring a large training cohort or a population-level interaction model. Its density model and interaction distance are learned from the source tissue, and each replicate supplies cell positions and types for simulation. Acquiring additional spatially resolved multiplexed tissue imaging samples can be costly, so generating several initial conditions extends the use of limited data. The ensemble allows modelers to identify conclusions that persist across alternative arrangements and those that depend on unresolved spatial organization.

It is important to distinguish between spatial uncertainty and a model’s intrinsic stochasticity. Repeating model seeds measures stochastic variation conditional on one arrangement, while varying arrangements introduces an additional source of uncertainty inspired by unobserved biology, which accounted for the majority of the variance in tumor burden we observed. An ensemble therefore measures how predictions depend on unresolved spatial organization while retaining selected interactions represented by the source tissue.

The size of the initialization effect depended on the model and on the tissue. Replicate-started runs varied in tumor burden at least as much as uniform-placement runs in 17 of 18 patients during the first 24 hours, and more than the measured tissue under repeated seeds in most patients as intended (Supplementary Fig. 15). tissueGenerator replicates revealed the part of prediction uncertainty that comes from the unresolved arrangement of cells, which repeated seeds of one image cannot expose. At the same time, tissueGenerator replicates kept spatial measures such as the tumor-contact trajectory closer to the measured tissue than uniform placement did (Supplementary Fig. 12). In tissues with few or no CD8 T cells, the differences among starting arrangements were smaller, because the model had few opportunities for contact-dependent killing. The value of a tissue-constrained ensemble therefore may depend on which interactions the agent-based model permits and on how the source tissue arranges the cells that take part in them.

### Limitations

The fidelity of tissues generated by the tissueGenerator is limited by the geometry it generates and the spatial resolution of its density model. Smoothed intensity maps and sampled compartments can miss strong clustering, fine gradients and irregular interfaces, leaving label assignment unable to reproduce some local contacts. Rare cell-type pairs compound this difficulty because a few edge differences can produce large relative errors. We therefore recommend assessing these relationships alongside their edge counts and absolute or edge-weighted errors. Refining density models and type-specific placement could improve contact fidelity, with convergence checks and whole-tissue benchmarks guiding the balance between accuracy and computational cost. Two-dimensional sections impose a further geometric constraint by omitting out-of-plane neighbors, while segmentation affects the cell sizes and contacts represented by circular cells. Extending packing and optimization to three-dimensional volumes, with contact validation against modality-specific segmentation graphs, could address this limitation. We also note that this tool generates plausible positions and sizes of cells (by type), but it could be further extended to generate other initial single-cell characteristics such as cell cycle status, metabolic states, and other single-cell initial conditions.

Our study focuses on a single agent-based model, initial conditions derived specifically from triple-negative breast cancer samples, and a 72-hour simulation window. Validation in additional models, longer simulations and other cancers, such as colorectal cancer, would establish how broadly the initialization effects apply. Furthermore, window boundaries and region sizes can change spatial summaries, known as the modifiable areal unit problem (MAUP)^25^. Since each cohort imaged different sized fields of view, true comparisons of the tissueGenerator’s performance on each data set are not possible without sub-sampling smaller regions of interest. Varying these smaller windows within the same tissues could separate spatial statistic artifacts due to MAUP and establish how many cores and replicates capture a patient’s spatial diversity.

In addition, we use the patient classification rules and biomarkers published with each of the clinical data sets we analyze without establishing how sensitive each biomarker is to alternative rules or thresholds^21,22^. Future applications of the tissueGenerator may be to assess biomarker reproducibility and survival associations found in multiplexed tissue imaging studies by generating tissue replicates to evaluate the power of statistical associations between spatial measurements and clinical outcome^15^.

## Conclusion

tissueGenerator generates patient-specific tissue ensembles that retain composition and selected local relationships while representing uncertainty in larger-scale organization. These ensembles let modelers quantify how alternative initial arrangements change the emergent behaviors of the model, such as the spatial arrangement of tumor–immune interactions and tumor burden. They identify conclusions that persist across spatial variation and those that require additional measurements of tissue architecture.

Future applications of this approach may be used to support the development and use of cancer patient digital twins by providing initial conditions built directly from a patient’s image^1^ and quantifying necessary uncertainty. Generated tissue ensembles may also be used to guide the design of bioprinted tissues for testing how spatial organization changes model predictions^26,27^, or for evaluating the robustness of spatial biomarkers discovered in multiplexed imaging data^15^. In addition, since generated tissue replicates recapitulate clinically meaningful biomarkers, these replicates could be used for data augmentation in data-hungry workflows or for generating virtual cancer patient cohorts for virtual clinical trials^28^. While the examples we used were drawn from cancer, tissueGenerator generates tissue replicates based on spatial relationships and tissue organization. Therefore, we may expect the tissueGenerator technique to generalize to broader problems in analyzing and simulating both healthy and diseased tissues. By making spatial uncertainty measurable, tissueGenerator gives modelers and experimentalists a way to evaluate how tissue architecture shapes a model’s predictions.

## Methods

### Tissue replicate generation

We generated tissue replicates from cell centers, radii, cell-type labels, and the observation window of each source region. We fitted one density model per source. Each replicate then sampled a new layout, packed cells into that layout, refined their positions, and assigned cell-type labels. Positions and radii remained fixed during label assignment. Independent random-number streams controlled layout sampling, packing, initial labels, and annealing. Supplementary Table 3 reports fitting and generation times.

Table 1 separates conserved quantities, optimization targets, fitted geometry, and evaluation measurements. We called measurements held out when they were excluded from the label-assignment objective. These measurements could still depend on spatial relationships represented in the fitted density model or geometry.

**Table 1.** Roles of statistics and quantities in replicate generation.

| Role | Statistics or quantities | Treatment |
|---|---|---|
| Exactly conserved | Requested layout cell count; allocated integer cell-type counts during labeling | Packing fills integer bin quotas. Label swaps preserve counts allocated from source proportions by largest-remainder rounding. |
| Optimized during annealing | Type-pair edge counts; mean type-specific neighbor counts; multiscale local composition; radius–type compatibility | Terms in Eq. 2 are minimized approximately. |
| Used in density or geometry fitting | Per-type intensity; density and composition trends; compartment areas and patch structure; boundary profiles; cell radii; normalized pair distances; hard-core violation fraction; first-shell graph factor | These quantities guide layout sampling, packing, refinement, and graph construction. |
| Evaluation set | 10-nearest-neighbor composition; cross-type *L*; positional similarity; calibrated-contact accuracy; spatial biomarkers; survival associations; agent-based model outcomes | These measurements are excluded from the label-assignment objective. Some are related to fitted quantities. |

### Density fitting

The density model estimated intensity, or cells per unit area, from each source region’s centers, radii, and types. Gaussian kernels produced an edge-corrected intensity map for each type on a 5 µm grid. Their bandwidths controlled the smoothing scale. Likelihood cross-validation selected a pooled bandwidth and per-type bandwidths, with the latter regularized toward the pooled value. Sparse types or types without sufficient likelihood improvement retained the pooled bandwidth.

The model tested planar and radial trends in density, cell-type composition, or both. Accepted trends were removed before estimating the remaining spatial structure. K-means clustering of per-type intensities divided the window into compartments, defined here as regions with similar intensities. Compartment densities came from cell counts per unit area. Composition came from the cells within each compartment, with shrinkage toward global proportions when a trend was removed. Density and composition were also estimated in bands of distance from compartment boundaries. These profiles guided composition and crowding near newly sampled boundaries.

The model inferred interior cell-free areas and tested for compact structures, including dense patches and rings. It also fitted log-radius distributions by cell type and local density, and recorded a radius-normalized pair-distance profile. These procedures used the package’s default settings (Extended Method 4).

### Layout sampling

We compared each source with 19 uniform packings of the same cell count and permuted labels. The test statistics were the variance of log density and a density-weighted departure from global composition. A source was classified as homogeneous when neither Monte Carlo test was significant at *α* = 0.05.

For heterogeneous sources, two correlated Gaussian random fields generated a new compartment arrangement with the fitted area fractions. Field correlation length and smoothness were calibrated against the source’s probability of sharing a compartment at each separation. Compartment and boundary profiles supplied local intensity and type probabilities. Accepted planar trends were reapplied in a new direction, and radial trends around a new center. Homogeneous sources supplied a uniform background. Inferred holes and detected compact structures could modify either background. Their positions were sampled anew, with fitted sizes and profiles guiding their placement (Extended Method 4).

### Packing

Each layout specified a total cell count and an intensity map. Integrated intensity allocated cells to square bins, with largest-remainder rounding producing integer quotas. Cells were placed sequentially at random positions within their bins^29,30^. A candidate was rejected when its distance from an existing cell was below *κ*(*r_i_* +*r_j_*), where *r_i_* and *r_j_* were their radii. The source’s 2nd percentile of nearest-neighbor distance divided by summed radii supplied *κ*, bounded to [0.5, 1.5]. This separation criterion differed from physical circle overlap, which occurs below *r_i_* + *r_j_*.

When repeated rejection prevented a bin from filling, remaining cells were inserted at positions with the greatest sampled clearance. Limited relaxation then reduced separation violations around those bins, subject to movement and iteration caps. Radii came from the source’s measured values at stratified quantiles. They were assigned by the rank of provisional draws conditioned on local density, preserving the measured radius distribution when replicate and source counts were equal.

### Position refinement

After packing, we refined positions to reduce error in the source’s pair-distance profile. Pair separation was expressed relative to cell size as *s_ij_* = *d_ij_*/(*r_i_* + *r_j_*), where *d_ij_* was planar center distance. The objective compared pair counts per cell over short separations, with lower weights at larger separations. Small proposed movements were accepted only when they reduced that error. Cells stayed within their quota bins and the window and avoided cell-free pixels. Moves obeyed displacement limits and could not create new hard-core violations. Refinement stopped at its iteration limit or when improvement fell below its threshold (Extended Method 5).

### Neighbor graph and target statistics

We represented cells as nodes in an undirected neighbor graph. An edge joined cells *i* and *j* when *d_ij_* ≤ *f*(*r_i_* +*r_j_*), where *d_ij_* was center distance and *f* was the interaction factor. The factor was learned once from the source’s first neighbor shell, the nearest range of elevated pair density. The package selected the first sufficiently supported minimum after that peak, or used *f* = 1.5 when no shell was supported. Source and replicate graphs used the same factor. Neighborhoods were truncated at the observation-window boundary. Extended Method 4 gives shell-detection criteria.

For *N* cells and *n_a_* cells of type *a*, source proportions were *p_a_* = *n_a_*/*N*. For each unordered type pair, the neighbor fraction was

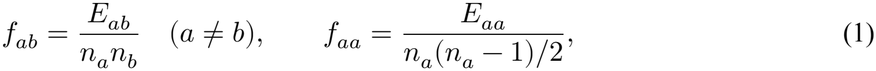

where *E_ab_* was the number of graph edges joining types *a* and *b*. A fraction whose denominator was zero, because a type was absent or had one cell, was set to zero. Under random labeling, each fraction has the graph density as its expectation. Differences between fractions therefore describe preferential same-type or different-type neighboring. Fixed-radius sensitivity graphs and biomarker contact graphs are defined in their respective analyses below.

#### Label assignment

We allocated integer type counts, 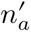, from source proportions by largest-remainder rounding. Initial labels were sampled from layout probabilities while respecting the remaining counts. For different types, target edge counts were 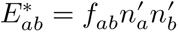^′^ ; same-type targets were 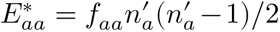 . Target mean neighbor counts were 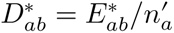^′^ for different types and 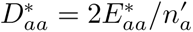 for the same type.

Local composition was compared at up to three spatial scales derived from kernel bandwidth, nearest-neighbor spacing, compartment patch length, boundary-band width, and window size. Iterative row and column rescaling adjusted local type probabilities toward the allocated totals, using 100 Sinkhorn iterations. Summing those probabilities within each bin supplied its expected type counts.

Simulated annealing^31^ minimized errors in edge counts, mean neighbor counts, and local composition, together with a penalty for radius–type incompatibility:

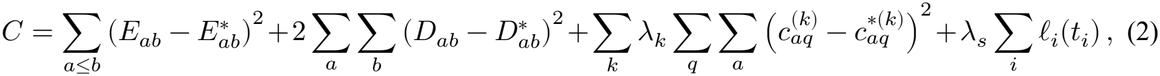

Here, *E_ab_* and *D_ab_* were the candidate edge and mean neighbor counts. At scale *k*, 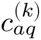 and 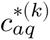 were the observed and expected type-*a* counts in bin *q*. The effective weights *λ_k_* were calibrated separately for each scale using a shuffled initial labeling. Each calibrated spatial term equaled that labeling’s edge-error term; their sum consequently depended on the number of scales. Extended Method 4 gives the normalization and fallback weights. The penalty *l_i_*(*t_i_*) was cell *i*’s negative log-radius likelihood for its assigned type *t_i_* at its local density. Its weight *λ_s_* was the replicate graph’s mean degree.

Each proposal swapped two uniformly selected labels, conserving allocated counts. We accepted cost change Δ*C* at temperature *T* with probability *min*(1, *exp*(−Δ*C*/*T*))^32^. Temperature decreased geometrically from 100 to below 0.1, with cooling factor 0.9999 and a cap of 100,000 iterations. We used one annealing run and retained its lowest-cost labeling. Supplementary Table 4 compares longer schedules and additional runs.

### Shared evaluation measurements

Package graphs used three-dimensional distances within a 1 µm slab, with replicate *z* coordinates in [0, 1] µm and source coordinates at *z* = 0. Density fitting, spacing refinement, and the paper’s configuration-feature calculations used planar coordinates. Thus, package-reported errors and planar evaluation measurements could differ for pairs near a graph threshold.

Small-scale features comprised cell-type proportions, pair fractions, and 10-nearest-neighbor composition. For types *a* and *b*, neighbor composition was the mean type-*b* fraction among each type-*a* cell’s 10 nearest neighbors. Patient configurations had 6 proportions, 21 unordered pair fractions, and 36 neighbor-composition entries. Larger-scale features were cross-type Ripley *L* functions^12^,

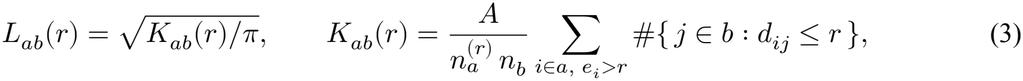

where *A* was window area, *e_i_* was focal cell *i*’s distance from the nearest window edge, and *d_ij_* was planar separation. The count 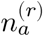 included only type-*a* focal cells farther than *r* from the boundary; *n_b_* included all type-*b* cells. For *a* = *b*, we excluded the focal cell and replaced *n_b_* with *n_b_* − 1. Border correction makes the estimate for a pair of types depend on which type is the focal type. We therefore kept one orientation per unordered pair, with the focal type first in alphabetical order of the six type names. The 21 functions comprise 15 cross-type and 6 same-type functions. We evaluated *r* at 10, 20, 30, 40, 60, and 80 µm.

Package divergence averaged 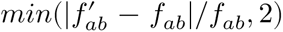 over pairs with positive source fractions, where primes denoted replicate values. Pairs zero in both configurations were omitted. A zero source fraction with a positive replicate fraction contributed the absolute difference, capped at 2. Missing replicate pairs contributed 1. Divergence was undefined when every pair was omitted. Composition error was half the summed absolute discrepancy between observed and expected type counts at the finest scale, divided by cell count. We also reported relative pair-fraction error weighted by source edge counts. Relative divergence emphasized rare pairs, whereas the edge-count objective emphasized abundant pairs.

For distance analyses, we subtracted each feature’s reference mean and divided by its reference standard deviation. Reference populations are specified separately below because they differed among analyses. Features with zero or undefined standard deviation were omitted or assigned unit scale according to the corresponding procedure. Missing standardized entries were replaced with zero.

### Synthetic reference processes

Seven labeled processes supplied reference tissues: random labels, three Potts models, a segregated disc, a linear gradient, and a rare-type random process. Each used cells with radii of 3 to 6 µm in a 300 µm square. Types A, B, and C had nominal proportions of 0.5, 0.3, and 0.2; the rare-type process used 0.90, 0.07, and 0.03. Potts construction used a 20 µm graph. Replicate matching instead used the size-scaled graph with fixed *f* = 1.5 because synthetic packings lacked a tissue-derived shell.

Each process supplied 20 independent references. We fitted the first five and generated 50 replicates per target. Recovery of matched fractions was assessed by relative error and whether the target fell within its replicates’ 5th–95th percentile band. A held-out feature was recovered when its pooled replicate mean lay within one reference standard deviation of the reference mean and at least half the replicates lay within the reference 5th–95th percentile band. Leave-one-out coverage among reference samples supplied a comparison. These bands described empirical distributions of configurations.

Held-out bias and distances were scaled by the process’s reference variation. Positional similarity was the largest one-to-one matched fraction within 3 µm, divided by the smaller configuration’s cell count. We sampled replicate pairs within targets and independent reference pairs for comparison, using up to 100 pairs per process. Extended Method 1 defines the Potts, segregated, and gradient processes.

### Patient data and source specificity

#### Keren cohort

The Keren et al. MIBI-TOF cohort contained 40 triple-negative breast cancer fields with segmentation images and cell annotations^21^. We derived centers and areas from 2048 × 2048-pixel label images at 0.39 µm per pixel. Equivalent radii were 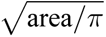. Original annotations were combined into Tumor, CD8 T, other T, B, Myeloid, and Stroma. Other T comprised regulatory, CD4, and CD3 T cells. NK cells, other immune cells, and unidentified objects were excluded, accounting for 4.7% of cells. Analyses used the full 798.72 × 798.72 µm field.

#### Meyer cohort

The Meyer et al. imaging mass cytometry cohort contained 450 samples from 215 triple-negative breast cancer patients and 928,993 cells^22^. We read centers, areas, 20 combined metaclusters, the steinbock graph^33^, and clinical data from the deposited SingleCellExperiment object^34^. Retained types were mapped to the same six categories. Each punch was approximated by a fitted circle, and its axis-aligned inscribed square was clipped to the imaged area. Squares required a side of at least 200 µm and at least 50 cells. All 450 samples passed, with a median side of 514 µm. Extended Method 6 gives pixel conversion, exclusions, and type mapping.

#### Source specificity and controls

We generated 30 replicates per Keren field and Meyer square. Random-placement controls drew uniform positions and permuted source labels, preserving source type counts without a separation constraint. Shuffled-label controls permuted labels on each replicate’s fixed positions and radii, preserving its type counts. Each control supplied 30 configurations per region.

Source specificity used negative standardized Euclidean distance as a score. Configuration–source pairs were positives, and comparisons with other patients’ regions were negatives. Other cores of the same Meyer patient were excluded. The area under the receiver operating characteristic curve (AUC) was the probability that a positive pair had a smaller distance than a negative pair, with half weight for ties. Nearest-region accuracy measured the fraction assigned to their own source. Confidence intervals used 1,000 patient-level bootstrap resamples, retaining each patient’s cores together.

Controls were compared in six feature spaces defined in Extended Method 7, with standardization across source regions. Figure 2c used pair fractions and neighbor composition for local features and cross-type *L* at 40 to 80 µm for larger-scale features. Proportions were excluded from these two comparisons. AUC differences used 2,000 paired patient-level bootstrap resamples. Two-sided *p* values were twice the smaller bootstrap tail probability with add-one smoothing. Holm adjustment covered the eight comparisons across spaces, controls, and cohorts. Mean configuration-to-source distance was also compared between generators by paired two-sided Wilcoxon signed-rank tests over regions.

For Fig. 2d, features were standardized across pooled sources and replicates. We compared own-core, other-core/same-patient, and other-patient distances for 211 Meyer patients with at least two cores. Local features included proportions, pair fractions, and neighbor composition; larger-scale features used cross-type *L* at 40 to 80 µm. Per-patient medians entered paired two-sided Wilcoxon tests, with Holm adjustment across six comparisons.

Patient-label permutation tested source specificity in pooled-standardized matched and held-out spaces. The statistic was median own-source distance minus median other-patient distance. We permuted patient labels 1,000 times within strata of equal core count, retaining cores together. Meyer other-patient comparisons used at most 2,000 sampled pairs per region. Supplementary Table 5 reports the permutation results. Source coverage used inclusive 2.5th–97.5th percentile intervals from 30 replicates.

Representative cases required at least 30 CD8 T and 30 myeloid cells. Selection minimized distance from the eligible-group median biomarker score, yielding Keren patients 8 and 41 and Meyer patients B12.07314 and B10.23487 (Extended Method 8). For Fig. 2b, the two closest replicates of Keren region 8 were selected using proportions, pair fractions, neighbor composition, and cross-type *L* at 10 to 80 µm. Features were divided by sample standard deviations across the 40 source fields. Zero or undefined scales were omitted, and missing squared differences contributed zero.

#### Variation among configurations consistent with a target

We compared eight constraint sets. One set, which we call the randomly labeled ensemble, packed and refined a layout sampled from the fitted density model but omitted the layout-based initial labeling and annealing. It assigned the same integer cell-type counts as the matched sets as a random permutation, so its composition equaled that of the matched sets exactly. The other seven sets also matched pair fractions, on the learned graph or on one of six fixed graphs. Three fixed graphs used size factors of 1.0, 1.5, or 3.0; three used center-distance thresholds of 10, 20, or 40 µm. Sets shared a fitted density model but used different geometry seeds.

We generated 30 configurations under each set for every source region. Spread was the mean pairwise Euclidean distance between replicates in standardized feature space. Each feature was standardized by its mean and standard deviation over the pooled sets within each region. We divided each set’s spread by the spread of the randomly labeled ensemble. Distance to the source was the mean standardized Euclidean distance from a set’s replicates to the source’s feature vector on the same scale. Matched features were proportions and learned-graph pair fractions; held-out features were neighbor composition and cross-type *L* at 10 to 80 µm. Ratios and distances were averaged across each Meyer patient’s cores, so each of the 40 Keren and 215 Meyer patients, 255 in total, contributed once. Paired two-sided Wilcoxon tests compared each constraint set with the randomly labeled ensemble, with Holm adjustment within each feature block (Fig. 3a, b).

Between-core comparisons used feature standard deviations across the 450 Meyer source squares. For each same-patient core pair, we compared source distance, ensemble-centroid distance, and the probability that a cross-ensemble distance exceeded a within-ensemble distance. Patient-level averages entered Spearman and partial Spearman analyses (Extended Method 2). For Fig. 3c, standardization instead used each patient’s pooled source cores and replicates. We compared mean pairwise source distance with pooled replicate distance in proportions and pair fractions, with 211 multi-core patients contributing once.

Principal component analysis of held-out features from 500 Keren region 8 replicates supplied the examples in Fig. 3d, e. We selected the 5th and 95th percentiles of the first component. Feature ranking and signed deviations in panels f and g followed Extended Method 7.

### Spatial biomarkers and survival analysis

#### Contact calibration and classification

Biomarker contacts used a separate centroid rule, *d_ij_* ≤ *r_i_* +*r_j_* +*δ*, where *δ* was a cohort-specific allowance in micrometers. We selected the allowance maximizing median edge Jaccard agreement with segmentation contacts in Keren or the deposited steinbock graph in Meyer. Selected allowances were 2.0 and 6.0 µm. Each analyzed source window supplied the reference for its replicates; comparisons with published classes were reported separately.

The Keren mixing score divided immune–tumor contacts by all contacts involving immune cells. Regions with fewer than 250 immune cells were cold. Other regions were compartmentalized below a score of 0.22 and mixed otherwise. We reported Cohen’s *κ* against source and published classes. Extended Method 9 gives segmentation-contact extraction and the immune-type definition.

Meyer CD8 T cells were infiltrating with at least three tumor neighbors, bystanding with one or two, and ignored with none. Counts were pooled across each patient’s cores. Patients were cold with no infiltrating cells or at most 10 infiltrating plus bystanding cells. Remaining patients were excluded with a bystanding-to-infiltrating ratio of at least 10 or at most 20 infiltrating cells, and inflamed otherwise. The zero-infiltrating clause reproduced the deposited classification. For replicate set *k*, counts from replicate *k* of each patient’s cores were pooled before classification.

Calibrated-contact accuracy compared contacts per cell for each unordered type pair. With source contacts per cell *c_ab_* and replicate values 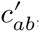, accuracy was 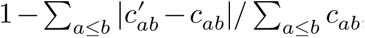, clipped at zero. We averaged over 10 replicates per region. This metric used the biomarker contact graph, rather than the generation graph.

#### Survival comparisons

Meyer Cox proportional-hazards models^35^ compared inflamed patients with cold or excluded patients for disease-free and overall survival. Models adjusted for age, grade, pT, pN, and pM. Each was fitted to published groups, source-square groups, and each of 30 replicate sets. Complete-case samples comprised 154 patients for disease-free and 191 for overall survival. Extended Method 3 specifies covariate coding and tie handling.

Kaplan–Meier curves and three-group log-rank tests compared published, source-square, and replicate-set assignments. Each replicate set contained one assignment per patient. Pooled curves reused each patient’s observed follow-up and event under 30 alternative assignments; they supplied a display, not independent outcomes. Shaded bands spanned the 5th–95th percentiles of separate-set curves. Tests used separate sets, with median *p* values and the number below 0.05 reported. Extended Method 3 gives endpoint eligibility for these tests.

### Tumor–immune simulations

#### Model and initialization

We used PhysiCell 1.14.2^19^ with the tumor–immune rules_sample model and its existing parameters and behavior rules^20^. Tumor, Myeloid, and CD8 T mapped to malignant epithelial cells, M0 macrophages, and effector T cells. Other T, B, and Stroma mapped to an added inert type. Representative patients followed the selection rule above. Low, median, and high cases within each biomarker group supplied 18 patients. Cold groups omitted the CD8 and myeloid eligibility threshold (Extended Method 8).

Coordinates were scaled by model radius divided by cohort median measured radius: 8.41 µm divided by 4.32 µm in Keren or 4.95 µm in Meyer. Scale factors were 1.949 and 1.699. This preserved the cohort-level spatial scale relative to model cell size. Domain half-width was the scaled half-window rounded upward to 20 µm voxels, using each Meyer patient’s square. Runs covered 72 h with snapshots every 60 min.

Each patient was simulated under three initialization regimes (see below for definitions) that each used the same coordinate scaling and type map (Extended Method 10).

#### Outcomes and comparisons

We compared three initialization regimes for each of the 18 patients. In regime A, cells were placed uniformly at random across the window and given the source tissue’s cell-type labels. In regime B, the measured tissue itself was the initial configuration. In regime C, the initial configurations were tissueGenerator replicates of that tissue. Regimes A and C each used 30 initial configurations under one model seed, so every run in those regimes was one independent sample that differed from the others only in its initial arrangement. Regime B used 30 model seeds of the one measured configuration, so its runs differed only in model randomness.

Tumor burden was the live tumor count, with normalized burden defined as that count divided by its value at 0 h. Tumor-contact fraction was the fraction of live tumor cells within contact distance of a live effector T cell. Contact distance was 1.1 times the sum of tumor radius and median live effector radius, using the nearest effector cell’s planar separation. Trajectory lines represented means and bands the 5th–95th percentiles across runs. Hourly offsets subtracted each patient’s regime B mean from the A or C mean at the same hour. Changes were differences between consecutive hourly means, compared over hours 1 to 72. For each run, we averaged the absolute hourly offset over those hours. We compared the 30 A runs with the 30 C runs of each patient using two-sided Mann–Whitney tests, Holm-adjusted across 18 patients. A sign test across patients summarized the direction of the difference.

Within each patient and regime, variance intervals used 1,000 bootstrap resamples of runs. We reported the ratios of regime C variance to regime A variance and of regime C variance to regime B variance at 6, 12, and 24 h without pooling patients or cohorts. A regime C variance at or above the regime A variance at any of those times meant that replicate initialization did not reduce early variability relative to random placement. A regime C variance at or below the regime B variance at any of those times meant that varying the arrangement added no variability beyond model randomness at the measured tissue.

We attributed the variance in predicted tumor burden to two sources. Variance across the regime C runs measured the effect of the initial arrangement, because those runs shared one model seed. Variance across the regime B runs measured the effect of model randomness, because those runs shared one arrangement. The arrangement share was the regime C variance divided by the sum of the regime C and regime B variances, computed at 6, 12, and 24 h for each patient, with 1,000 bootstrap resamples of runs for its interval. Supplementary Fig. 14 shows the share for each patient in regime C.

### Software and reproducibility

Replicate generation used Python 3.12.13 and tissueGenerator 0.2.0 (tissue_generator, commit 851faf9) with the adaptive strategy^18^. Generation used the source-learned size-scaled graph, except for the synthetic and sensitivity settings specified above. Computation used an AMD EPYC 7513 processor and 128 hardware threads.

Dependencies included NumPy 2.5.3^36^, SciPy 1.18.1^37^, pandas 3.0.5, NetworkX 3.6.1^38^, scikit-learn 1.9.1^39^, and statsmodels 0.15.0. Figures used Matplotlib^40^. PhysiCell 1.14.2 was built with g++ 9.4.0 and used four OpenMP threads per run. Simulation processing used NumPy 2.0.2, SciPy 1.13.1, pandas 2.3.3, and pyarrow 21.0.0. Repeated simulations with identical configurations and model seeds assessed computational reproducibility (Supplementary Fig. 16).

Replicate streams were derived from the master seed and replicate index using NumPy SeedSequence, with separate streams for generation stages. Repository execution instructions specify commands and inputs for reproducing the analyses and figures.

## Data availability

The multiplexed ion beam imaging data of Keren et al.^21^ were obtained from https://www.angelolab.com/mibi-data. The imaging mass cytometry data of Meyer et al.^22^ were obtained from the authors’ Zenodo deposit^34^. All other data is available via Zenodo at https://doi.org/10.5281/zenodo.22824737.

## Code availability

The tissueGenerator package (tissue_generator 0.2.0, commit 851faf9) is available at https://github.com/emcramer/tissue_generator under the MIT license and archived at Zenodo under DOI 10.5281/zenodo.25508603^18^. The analysis code, configuration files, figure scripts and manuscript sources are available at https://github.com/emcramer/tissue-simulator-paper. PhysiCell 1.14.2 was built from the tagged release with the model files included in the repository.

## Acknowledgements

This research is supported by the Jayne Koskinas Ted Giovanis Foundation for Health and Policy, a private foundation committed to critical funding of cancer research. The opinions, findings, conclusions, or recommendations expressed in this material are those of the author(s) and not necessarily those of the Jayne Koskinas Ted Giovanis Foundation for Health and Policy, or its directors, officers, or staff. E.M.C was supported by the NIH/NCI 1T32CA254888 and by the NIH/NIGMS 5T32GM141938. P.M., H.L.R., and R.H. were additionally supported by NIH/NCI U24CA284156.

## Author contributions

E.M.C.: conceptualization, formal analysis, investigation, methodology, software, validation, visualization, writing – original draft, and writing – review and editing. H.L.R.: methodology, writing – review and editing. R.H.: methodology, writing - review and editing. P.M.: methodology, funding acquisition, and writing – review and editing. L.M.H.: funding acquisition, supervision, and writing – review and editing. Y.H.C.: conceptualization, methodology, funding acquisition, resources, supervision, and writing – review and editing.

