## Supplement for "Spatial uncertainty in tumor architecture shapes agent-based model predictions"


#### Supplementary information

Supplementary information for “Spatial uncertainty in tumor architecture shapes agent-based model predictions.”

### Supplementary Figures

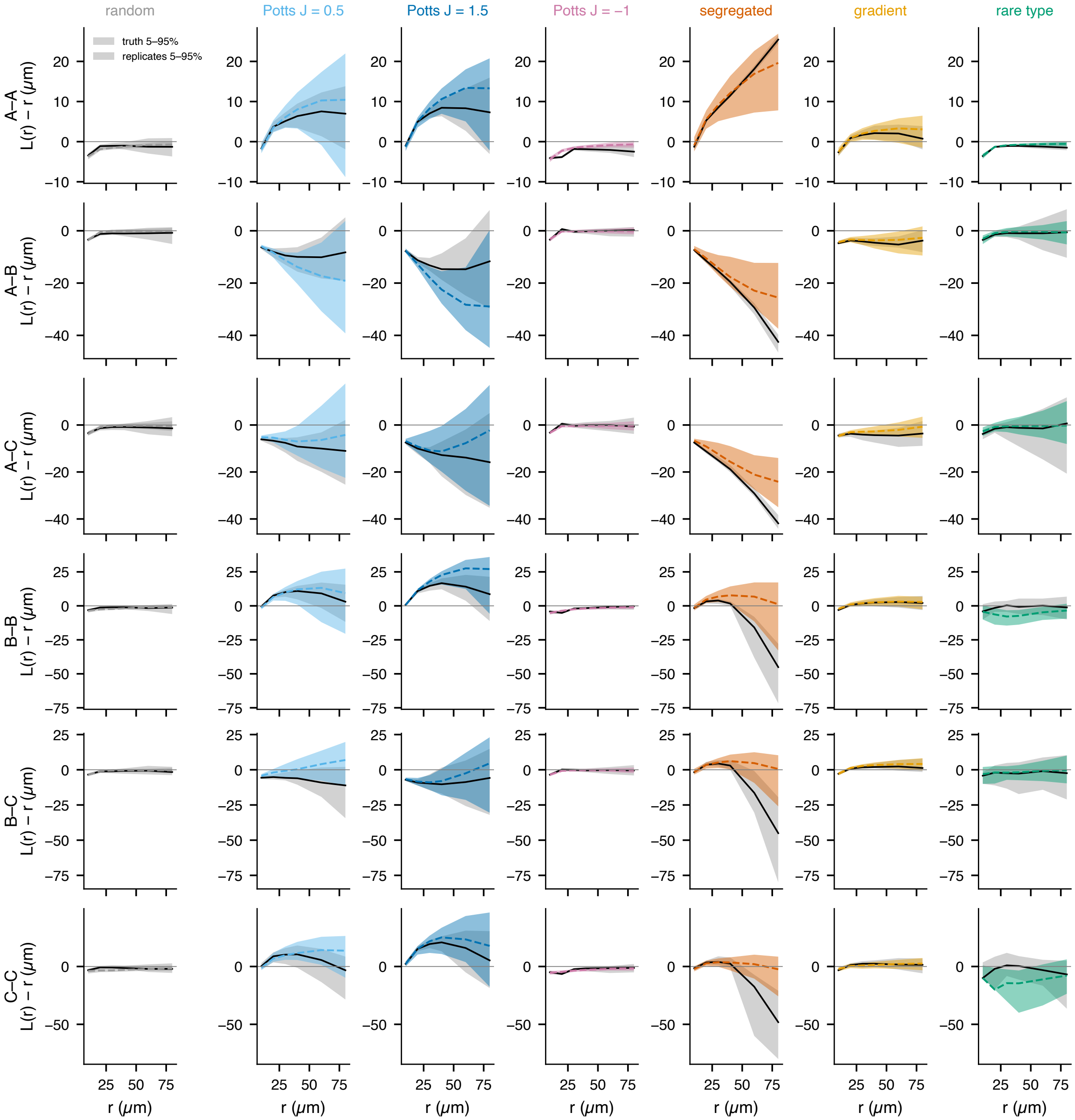


**Supplementary Figure 1.** Cross-type $L(r) - r$ functions for seven synthetic processes. Rows show cell-type pairs and columns show processes. Gray bands and solid black lines show the 5th–95th percentiles and medians of 20 independent reference tissues per process. Colored bands and dashed lines show the corresponding summaries of 250 replicates, with pair fractions matched on the size-scaled graph at factor 1.5. Estimates use border correction. The segregated A-type disc leaves few eligible B-type and C-type focal cells at distances of 60 µm or greater.

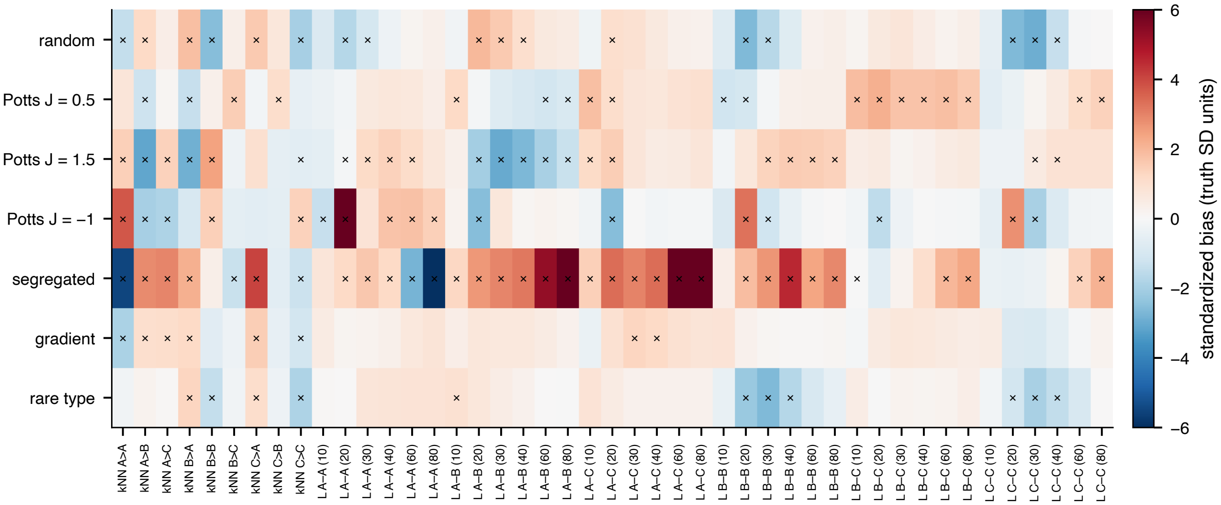


**Supplementary Figure 2.** Standardized bias of held-out measurements in seven synthetic processes. Columns show 45 measurements and rows show processes. Bias is the replicate mean minus the reference mean, divided by the reference standard deviation (SD). Each process contributes 20 references and 250 replicates. Colors are clipped at ±6 SD. Crosses mark absolute bias above 1 SD or fewer than half the replicates inside the reference 5th–95th percentile interval.

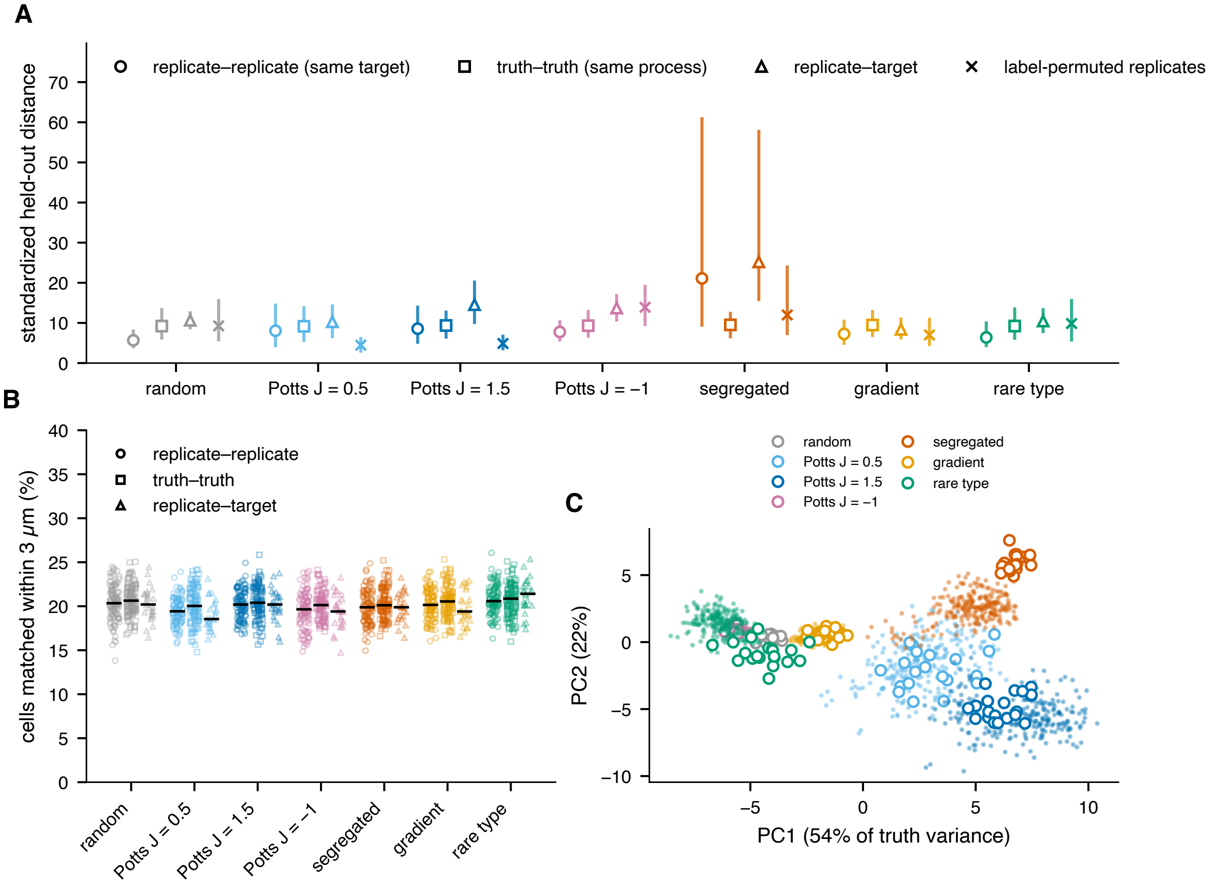


**Supplementary Figure 3.** Spatial diversity of synthetic replicates. (a) Distances between held-out feature vectors, scaled by the reference standard deviation within each process. Vectors contain nine neighbor-composition entries and 36 cross-type $L$ values. Markers show medians and bars show 5th–95th percentiles. Circles represent same-target replicate pairs (6,125 per process), squares reference pairs (190), triangles replicate–target comparisons (250), and crosses pairs of label-permuted replicates (225). (b) Positions matched one-to-one within 3 µm. Circles represent replicate pairs (100 per process), squares reference pairs (100), and triangles replicate–target comparisons (25). Black bars show medians. (c) Principal component analysis fitted to held-out features from 140 reference tissues. Open circles show references and dots show replicates. Axes report the explained reference variance.

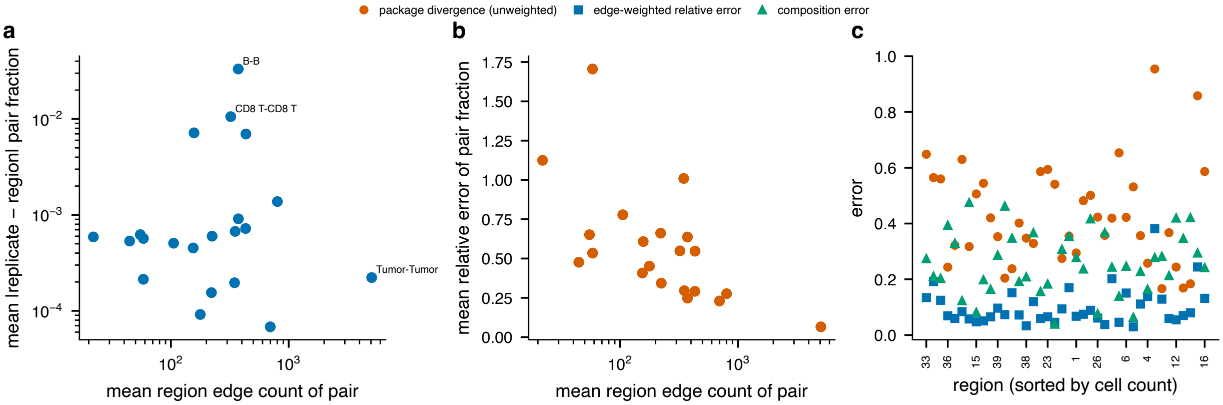


**Supplementary Figure 4.** Pair-fraction errors in Keren. Fractions use the learned size-scaled graph. (a, b) Mean absolute and relative errors against mean source edge count for each type pair. Annotations identify B–B, CD8 T–CD8 T, and Tumor–Tumor. Points summarize 30 replicates per source. Absolute errors include all eligible source fractions. Relative errors omit zero source fractions. (c) Mean package divergence (vermillion circles), edge-weighted relative error (blue squares), and composition error (green triangles) for 40 fields ordered by source cell count. Divergence weights eligible type pairs equally. Edge-weighted error weights them by source edge count. Composition error measures discrepancies in expected local type counts.

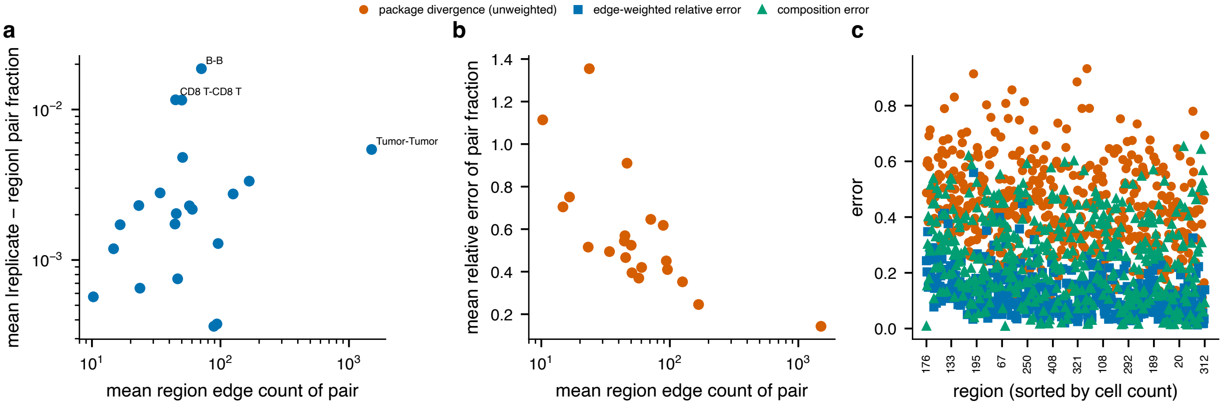


**Supplementary Figure 5.** Pair-fraction errors in Meyer. Fractions use the learned size-scaled graph. (a, b) Mean absolute and relative errors against mean source edge count for each type pair. Annotations identify B–B, CD8 T–CD8 T, and Tumor–Tumor. Points summarize 30 replicates per source. Absolute errors include all eligible source fractions. Relative errors omit zero source fractions. (c) Mean package divergence (vermillion circles), edge-weighted relative error (blue squares), and composition error (green triangles) for 450 squares ordered by source cell count. Divergence weights eligible type pairs equally. Edge-weighted error weights them by source edge count. Composition error measures discrepancies in expected local type counts.

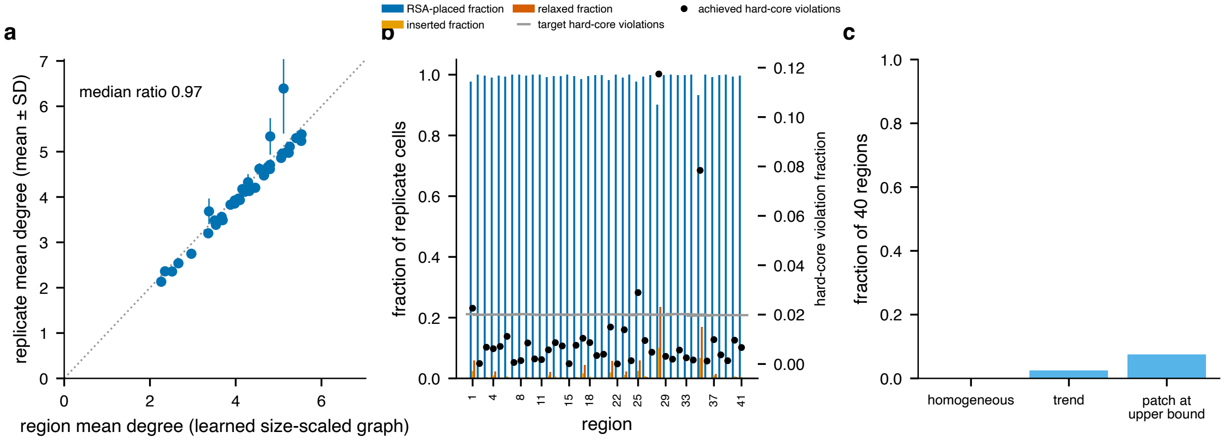


**Supplementary Figure 6.** Geometry and placement diagnostics in Keren. (a) Replicate mean degree against source mean degree on the learned size-scaled graph. Points and whiskers show the mean and standard deviation across 30 replicates per field. The dotted line marks identity. (b) Fractions placed directly, inserted at greatest sampled clearance, or moved during relaxation. Bars use replicate cell count as the denominator. Relaxed cells can also occur in the first two categories. Black points and gray ticks show achieved and target hard-core violation fractions on the right axis. These fractions concern the radius-scaled separation criterion, rather than physical circle overlap. (c) Fractions of fits classified as homogeneous or flagged for a density trend or an upper-bound patch length.

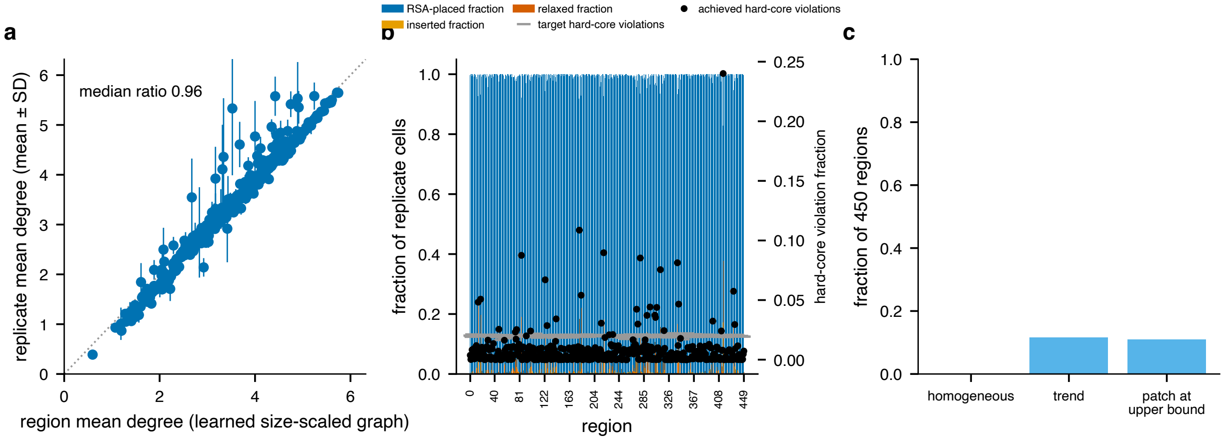


**Supplementary Figure 7.** Geometry and placement diagnostics in Meyer. (a) Replicate mean degree against source mean degree on the learned size-scaled graph. Points and whiskers show the mean and standard deviation across 30 replicates per square. The dotted line marks identity. (b) Fractions placed directly, inserted at greatest sampled clearance, or moved during relaxation. Bars use replicate cell count as the denominator. Relaxed cells can also occur in the first two categories. Black points and gray ticks show achieved and target hard-core violation fractions on the right axis. These fractions concern the radius-scaled separation criterion, rather than physical circle overlap. (c) Fractions of fits classified as homogeneous or flagged for a density trend or an upper-bound patch length.

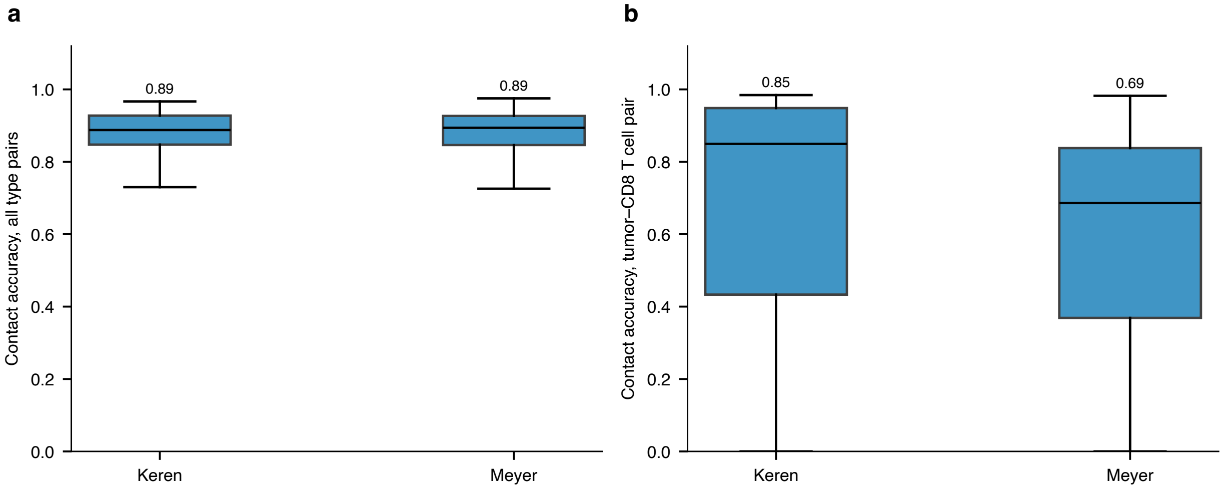


**Supplementary Figure 8.** Agreement in calibrated cell contacts. (a) Accuracy across unordered cell-type pairs. (b) Accuracy for Tumor–CD8 T alone. Accuracy is one minus the summed absolute difference in replicate and source contacts per cell, divided by source contacts per cell and clipped at zero. Contacts use allowances of 2 µm in Keren and 6 µm in Meyer beyond the summed radii. Each region contributes its mean across 10 replicates, giving 40 Keren fields and 450 Meyer squares in panel a. Panel b excludes regions without source Tumor–CD8 T contacts. Boxes show quartiles, whiskers extend to 1.5 interquartile ranges, and labels give medians. Outliers are omitted. Accuracy of 1 indicates identical contact counts per cell.

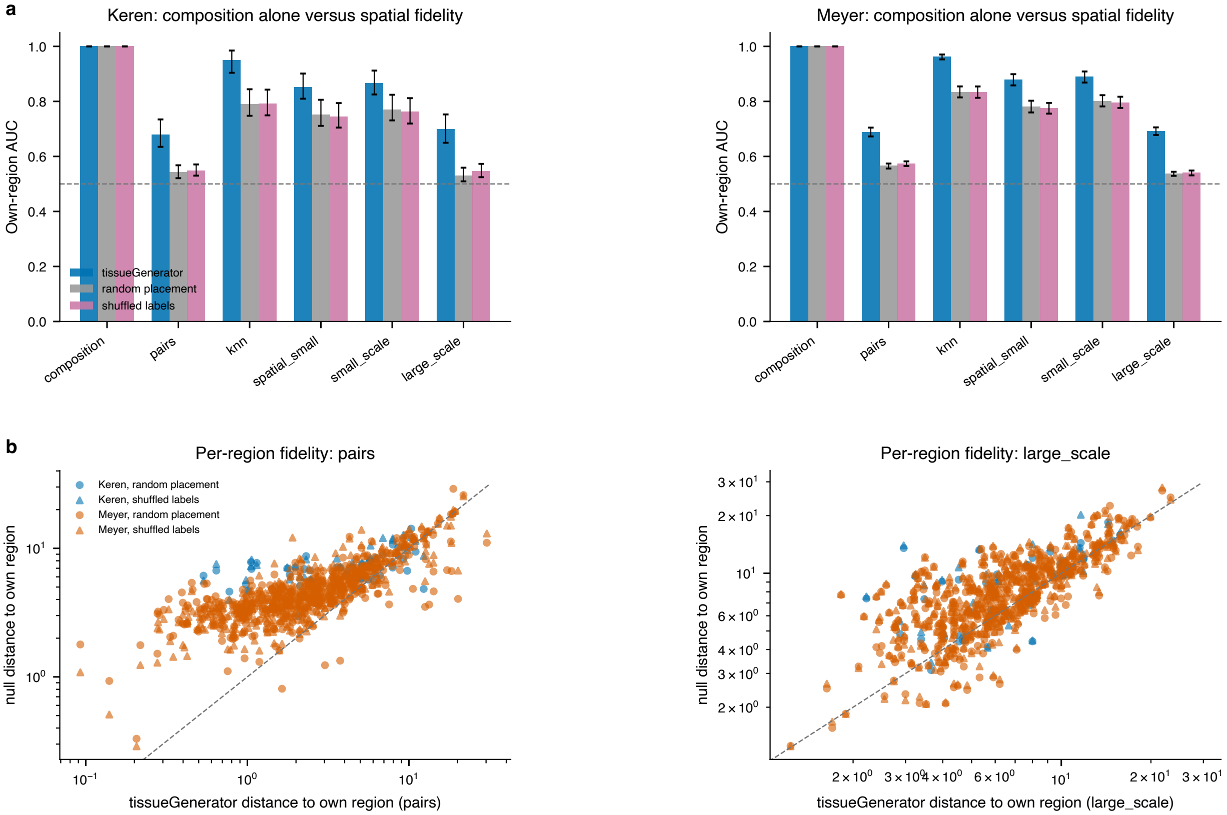


**Supplementary Figure 9.** Source specificity under composition-preserving controls. (a) Area under the receiver operating characteristic curve (AUC) for identifying source regions in Keren and Meyer. Whiskers show 95% confidence intervals from 1,000 patient-level bootstrap resamples, retaining each Meyer patient's cores together. Features were standardized across source regions. The dashed line marks chance, AUC 0.5. Feature groups are defined in Extended Method 7. (b) Mean standardized configuration-to-source distances for tissueGenerator versus uniform-placement and shuffled-label controls. Left panels use pair fractions and right panels use cross-type $L$ at 40 to 80 µm. Blue points represent Keren fields and vermillion points Meyer squares. Circles represent uniform placement and triangles shuffled labels. Points above identity indicate larger control distances. Both axes are logarithmic.

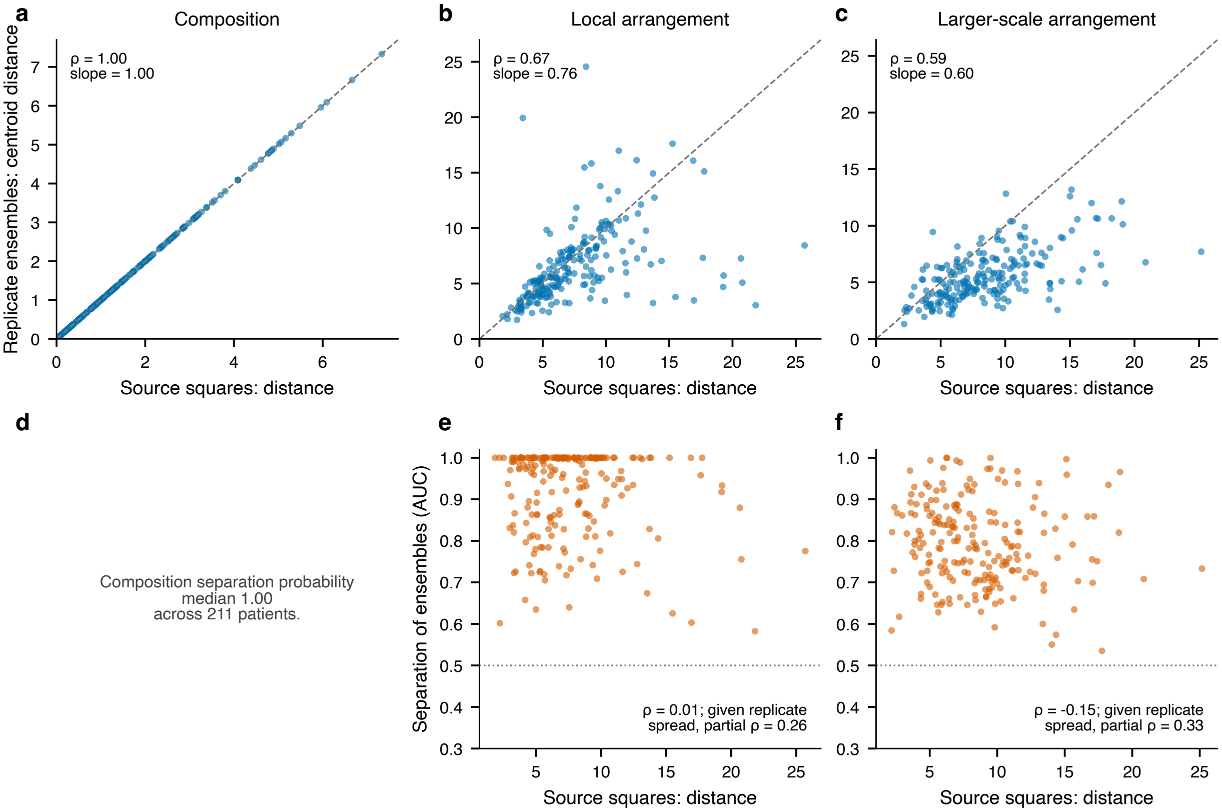


**Supplementary Figure 10.** Preservation of differences between Meyer core squares. Points represent 211 patients, with quantities averaged across each patient’s core pairs (271 pairs total). Features were standardized across 450 source squares. (a–c) Source distance against ensemble-centroid distance for proportions, local features, and cross-type $L$ at 40 to 80 µm. Local features combine pair fractions and 10-nearest-neighbor composition. Ensembles contain 30 replicates per square. Dashed lines mark identity. Annotations give Spearman $\rho$ and slopes through the origin. (d) Summary of composition-based separation in the analyzed ensembles. (e, f) Probability that a cross-ensemble distance exceeds a within-ensemble distance, against source distance. Ties receive half weight. The dotted line at 0.5 marks no separation by this criterion. Annotations give Spearman $\rho$ and partial $\rho$ after accounting for within-ensemble spread. Tests are unadjusted.

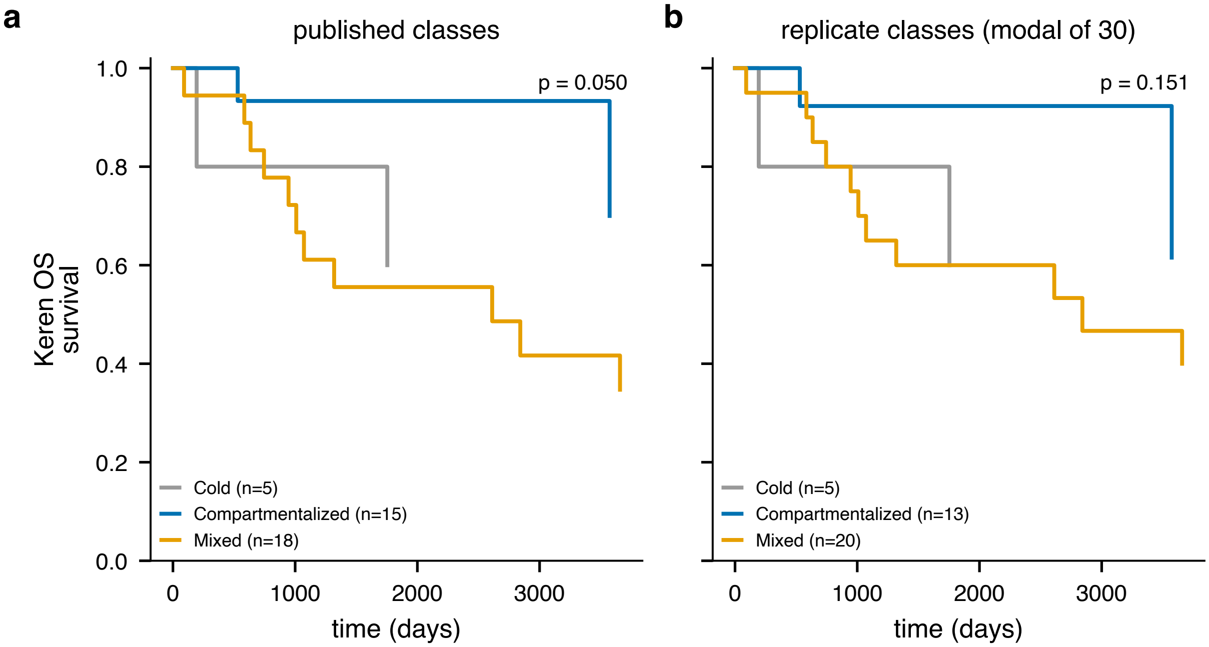


**Supplementary Figure 11.** Keren overall survival by tumor–immune architecture class. (a) Kaplan–Meier curves for published classes. (b) Curves for each patient’s most frequent class across 30 replicates. Two patients lacked clinical records and were excluded, leaving 38 patients and 15 deaths. Time is in days. Censored patients contribute follow-up without an event. Legends report group sizes and annotations report three-group log-rank $p$ values.

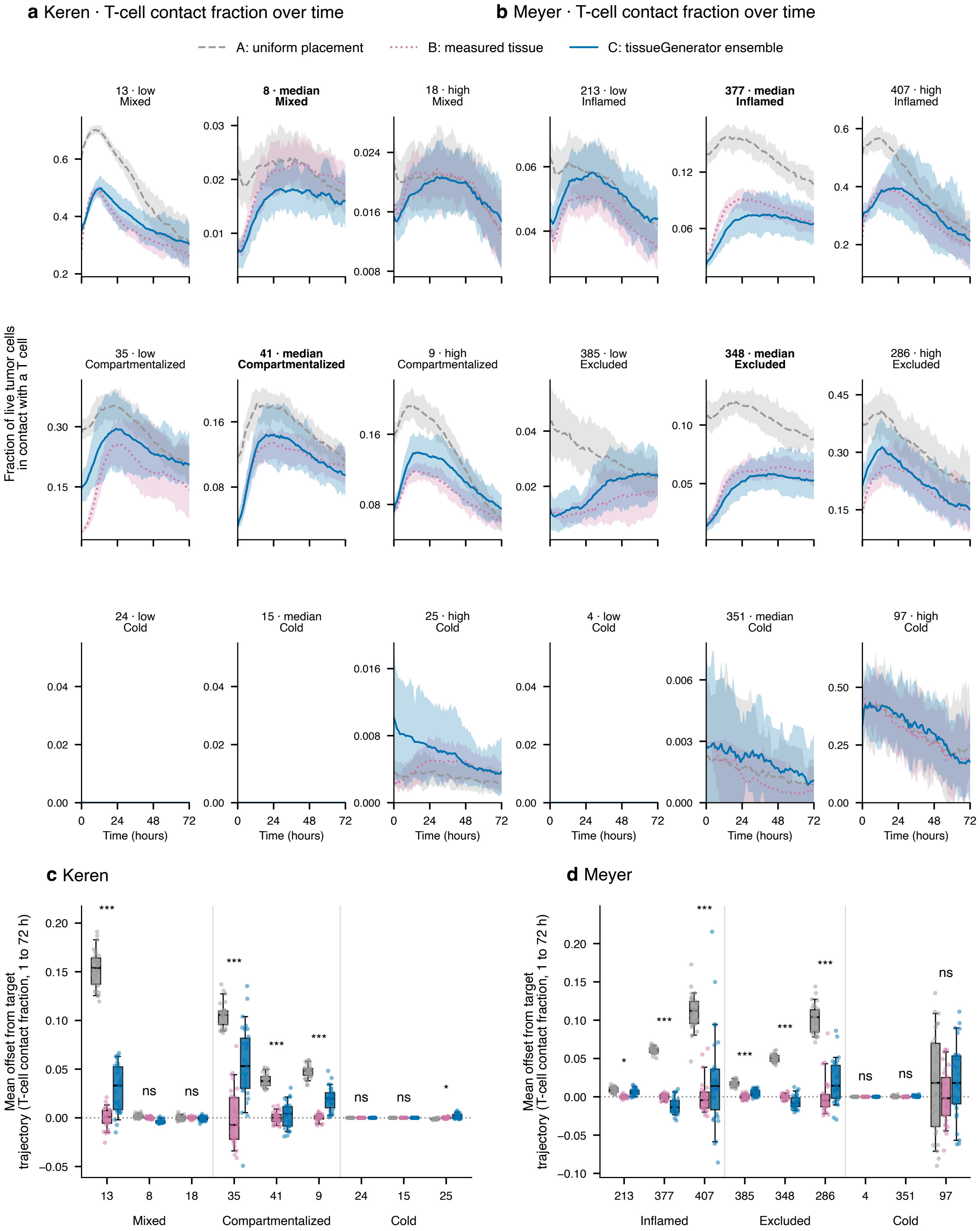


a Keren · T-cell contact fraction over time
b Meyer · T-cell contact fraction over time
A: uniform placement
B: measured tissue
C: tissueGenerator ensemble
Fraction of live tumor cells in contact with a T cell
13 · low Mixed
0.2 0.4 0.6
8 · median Mixed
0.01 0.02 0.03
18 · high Mixed
0.008 0.016 0.024
213 · low Inflamed
0.04 0.06
377 · median Inflamed
0.06 0.12
407 · high Inflamed
0.2 0.4 0.6
35 · low Compartmentalized
0.15 0.30
41 · median Compartmentalized
0.08 0.16
9 · high Compartmentalized
0.08 0.16
385 · low Excluded
0.02 0.04
348 · median Excluded
0.05 0.10
286 · high Excluded
0.15 0.30 0.45
24 · low Cold
0.00 0.02 0.04
0 24 48 72
Time (hours)
15 · median Cold
0.00 0.02 0.04
0 24 48 72
Time (hours)
25 · high Cold
0.000 0.008 0.016
0 24 48 72
Time (hours)
4 · low Cold
0.00 0.02 0.04
0 24 48 72
Time (hours)
351 · median Cold
0.000 0.003 0.006
0 24 48 72
Time (hours)
97 · high Cold
0.00 0.25 0.50
0 24 48 72
Time (hours)
c Keren
Mean offset from target trajectory (T-cell contact fraction, 1 to 72 h)
−0.05 0.00 0.05 0.10 0.15 0.20
*** ns ns *** *** *** ns ns *
13 8 18 35 41 9 24 15 25
Mixed Compartmentalized Cold
d Meyer
Mean offset from target trajectory (T-cell contact fraction, 1 to 72 h)
−0.10 −0.05 0.00 0.05 0.10 0.15 0.20
* *** *** *** *** *** ns ns ns
213 377 407 385 348 286 4 351 97
Inflamed Excluded Cold

**Supplementary Figure 12.** CD8–tumor contact trajectories and offsets from measured tissue. Gray dashed, pink dotted, and blue solid lines represent uniform placement (A), measured tissue (B), and replicate ensembles (C). (a, b) Fractions of live tumor cells within contact distance of a live effector T cell over 72 h for nine Keren and nine Meyer cases. Contact distance is defined in Methods. Lines show means and bands show 5th–95th percentiles across runs. (c, d) Each run’s mean signed offset from its patient’s B trajectory over hours 1 to 72. Positive offsets indicate more contact than B. Boxes show quartiles and points show runs. Stars compare the mean absolute hourly offsets of the 30 A runs with those of the 30 C runs by two-sided Mann–Whitney tests, Holm-adjusted across 18 patients. Symbols indicate $p < 0.05$ (*), $p < 0.01$ (**), $p < 0.001$ (***), or no significant difference (ns).

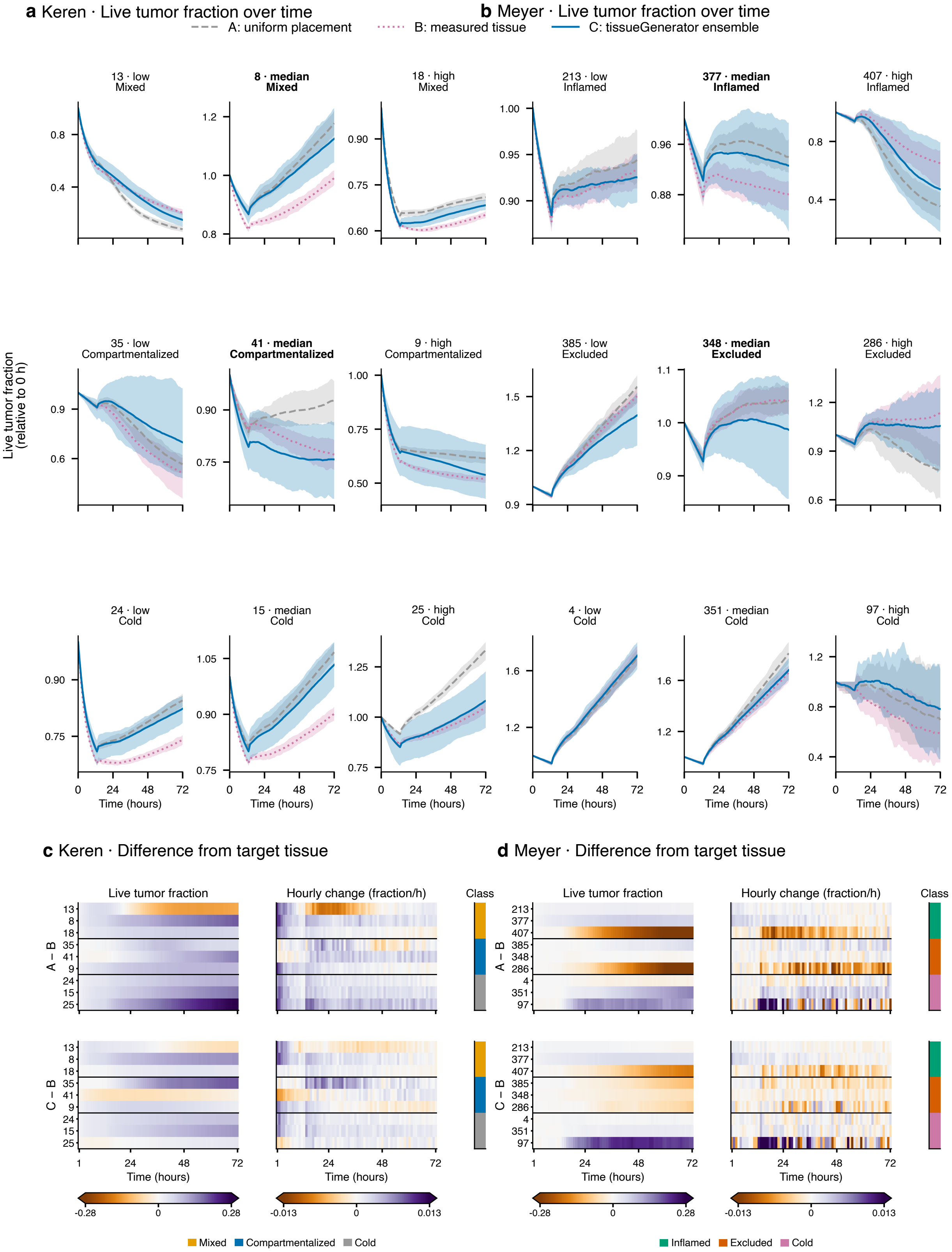

a Keren · Live tumor fraction over time
b Meyer · Live tumor fraction over time
A: uniform placement
B: measured tissue
C: tissueGenerator ensemble
Live tumor fraction (relative to 0 h)
13 · low Mixed
0.8
0.4
8 · median Mixed
1.2
1.0
0.8
18 · high Mixed
0.90
0.75
0.60
213 · low Inflamed
1.00
0.95
0.90
377 · median Inflamed
0.96
0.88
407 · high Inflamed
0.8
0.4
35 · low Compartmentalized
0.9
0.6
41 · median Compartmentalized
0.90
0.75
9 · high Compartmentalized
1.00
0.75
0.50
385 · low Excluded
1.5
1.2
0.9
348 · median Excluded
1.1
1.0
0.9
286 · high Excluded
1.2
0.9
0.6
24 · low Cold
0.90
0.75
0 24 48 72
Time (hours)
15 · median Cold
1.05
0.90
0.75
0 24 48 72
Time (hours)
25 · high Cold
1.25
1.00
0.75
0 24 48 72
Time (hours)
4 · low Cold
1.6
1.2
0 24 48 72
Time (hours)
351 · median Cold
1.6
1.2
0 24 48 72
Time (hours)
97 · high Cold
1.2
0.8
0.4
0 24 48 72
Time (hours)
c Keren · Difference from target tissue
Live tumor fraction
Hourly change (fraction/h)
Class
A − B
13 8 18 35 41 9 24 15 25
C − B
13 8 18 35 41 9 24 15 25
1 24 48 72
Time (hours)
1 24 48 72
Time (hours)
-0.28 0 0.28
-0.013 0 0.013
Mixed
Compartmentalized
Cold
d Meyer · Difference from target tissue
Live tumor fraction
Hourly change (fraction/h)
Class
A − B
213 377 407 385 348 286 4 351 97
C − B
213 377 407 385 348 286 4 351 97
1 24 48 72
Time (hours)
1 24 48 72
Time (hours)
-0.28 0 0.28
-0.013 0 0.013
Inflamed
Excluded
Cold

**Supplementary Figure 13.** Tumor-burden trajectories under alternative initial arrangements. Gray dashed, pink dotted, and blue solid lines represent uniform placement (A), measured tissue (B), and replicate ensembles (C). (a, b) Normalized live tumor counts over 72 h for nine Keren and nine Meyer cases. Each count is divided by its run’s initial count. Lines show means and bands show 5th–95th percentiles across runs. Rows identify groups and columns low, median, and high cases. Bold titles mark the median cases of the Keren mixed and compartmentalized groups and of the Meyer inflamed and excluded groups. Vertical scales vary by patient. (c, d) Mean offsets from B and differences in consecutive-hour changes over hours 1 to 72. Upper and lower heatmaps show $A - B$ and $C - B$. Left panels show offsets and right panels changes in units of normalized count per hour. Orange indicates lower values than B, purple higher values, and white agreement. Each measure shares a symmetric color scale across regimes and cohorts, clipped at the pooled 99th percentile. Class strips identify Keren mixed, compartmentalized, and cold groups in orange, blue, and gray, and Meyer inflamed, excluded, and cold groups in green, vermillion, and purple.

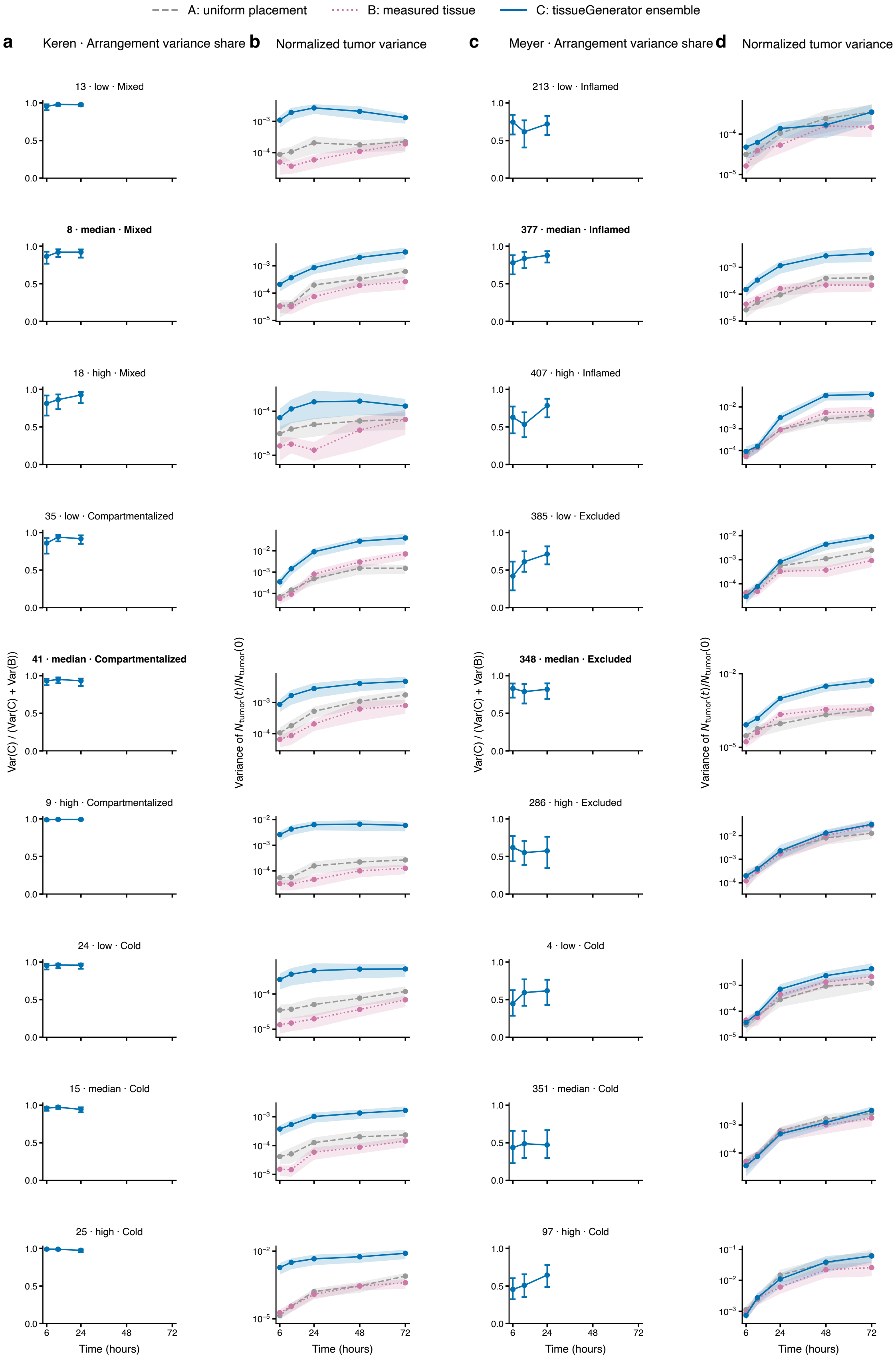

A: uniform placement
B: measured tissue
C: tissueGenerator ensemble
a
Keren · Arrangement variance share
b
Normalized tumor variance
c
Meyer · Arrangement variance share
d
Normalized tumor variance
13 · low · Mixed
8 · median · Mixed
18 · high · Mixed
35 · low · Compartmentalized
41 · median · Compartmentalized
9 · high · Compartmentalized
24 · low · Cold
15 · median · Cold
25 · high · Cold
213 · low · Inflamed
377 · median · Inflamed
407 · high · Inflamed
385 · low · Excluded
348 · median · Excluded
286 · high · Excluded
4 · low · Cold
351 · median · Cold
97 · high · Cold
Var(C) / (Var(C) + Var(B))
Variance of $N_{\mathrm{tumor}}(t)/N_{\mathrm{tumor}}(0)$
Var(C) / (Var(C) + Var(B))
Variance of $N_{\mathrm{tumor}}(t)/N_{\mathrm{tumor}}(0)$
0.0 0.5 1.0
$10^{-5}$ $10^{-4}$ $10^{-3}$ $10^{-2}$ $10^{-1}$
6 24 48 72
Time (hours)
Time (hours)
Time (hours)
Time (hours)

**Supplementary Figure 14.** Configuration share and normalized tumor-burden variance. Rows show nine Keren and nine Meyer cases; bold titles mark the median cases of the Keren mixed and compartmentalized groups and of the Meyer inflamed and excluded groups. (a, c) Configuration share for replicate ensembles (C) at 6, 12, and 24 h, defined in Methods as the variance across the 30 C runs divided by the sum of that variance and the variance across the 30 measured-tissue (B) runs. Error bars show 95% intervals from 1,000 bootstrap resamples of runs. (b, d) Variance of normalized live tumor count for uniform placement (A, gray dashed), B (pink dotted), and C (blue solid). Counts are normalized by each run’s initial count. Shading shows 95% intervals from 1,000 bootstrap resamples of runs. Shares use a common 0–1 scale. Variance axes are logarithmic and vary by patient. Measurements are shown at 6, 12, 24, 48, and 72 h.

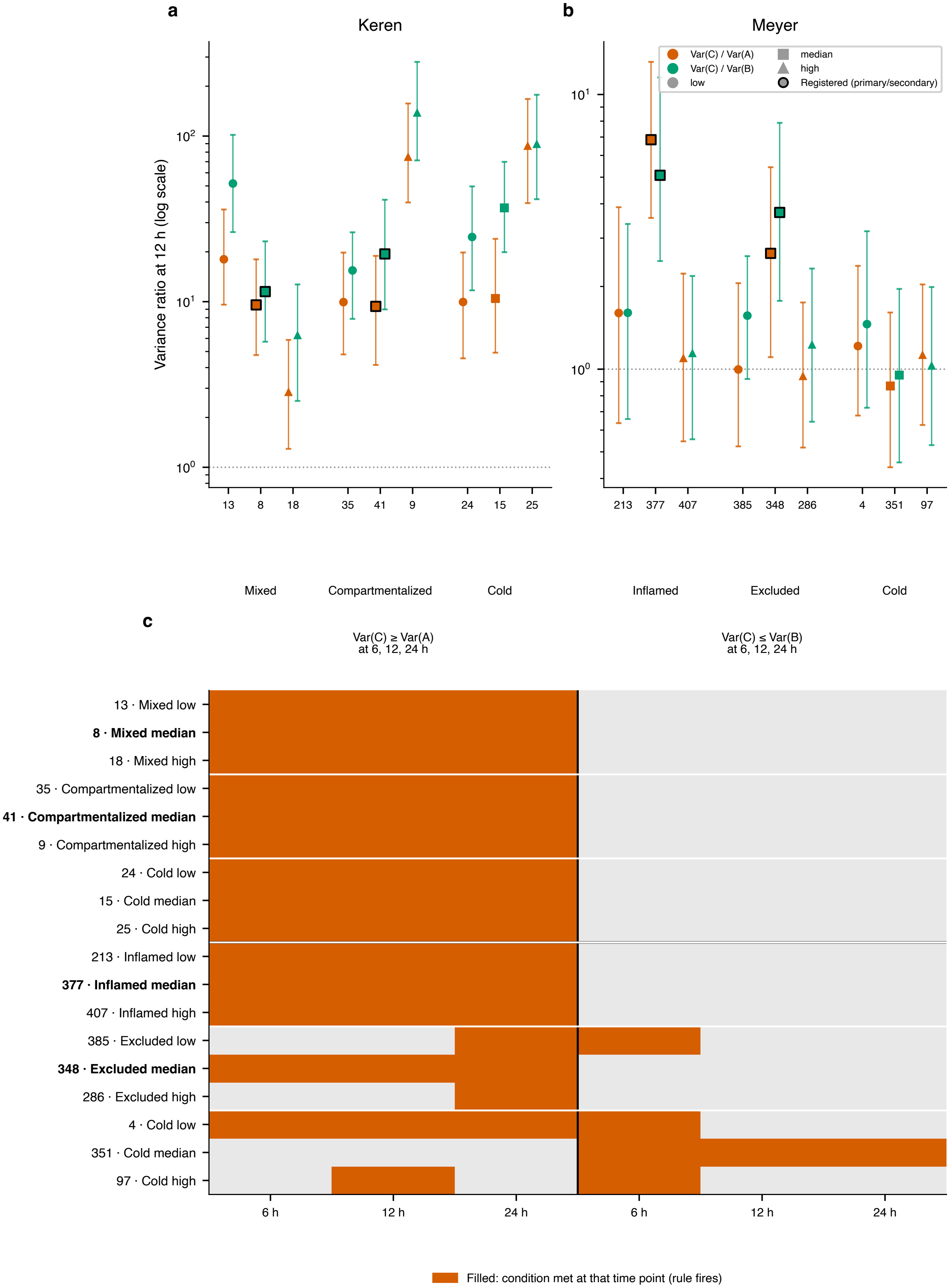

a
Keren
Variance ratio at 12 h (log scale)
$10^2$
$10^1$
$10^0$
13 8 18 35 41 9 24 15 25
Mixed
Compartmentalized
Cold
b
Meyer
Var(C) / Var(A)
Var(C) / Var(B)
low
median
high
Registered (primary/secondary)
$10^1$
$10^0$
213 377 407 385 348 286 4 351 97
Inflamed
Excluded
Cold
c
Var(C) ≥ Var(A)
at 6, 12, 24 h
Var(C) ≤ Var(B)
at 6, 12, 24 h
13 · Mixed low
8 · Mixed median
18 · Mixed high
35 · Compartmentalized low
41 · Compartmentalized median
9 · Compartmentalized high
24 · Cold low
15 · Cold median
25 · Cold high
213 · Inflamed low
377 · Inflamed median
407 · Inflamed high
385 · Excluded low
348 · Excluded median
286 · Excluded high
4 · Cold low
351 · Cold median
97 · Cold high
6 h 12 h 24 h 6 h 12 h 24 h
Filled: condition met at that time point (rule fires)

**Supplementary Figure 15.** Tumor-burden variance ratios. A denotes uniform placement, B measured tissue, and C replicate ensembles. (a, b) Ratios of C variance to A variance (orange) and of C variance to B variance (green) at 12 h for nine Keren and nine Meyer cases. Variance concerns live tumor count divided by its initial value. Axes are logarithmic and the dotted line marks 1. Error bars show 95% bootstrap confidence intervals over runs. Circles, squares, and triangles identify low, median, and high cases within groups. The median cases of the Keren mixed and compartmentalized groups and of the Meyer inflamed and excluded groups are outlined. (c) Whether C variance was at or above A variance, and whether C variance was at or below B variance, at 6, 12, and 24 h. Filled cells indicate that the condition held. The same cases are in bold.

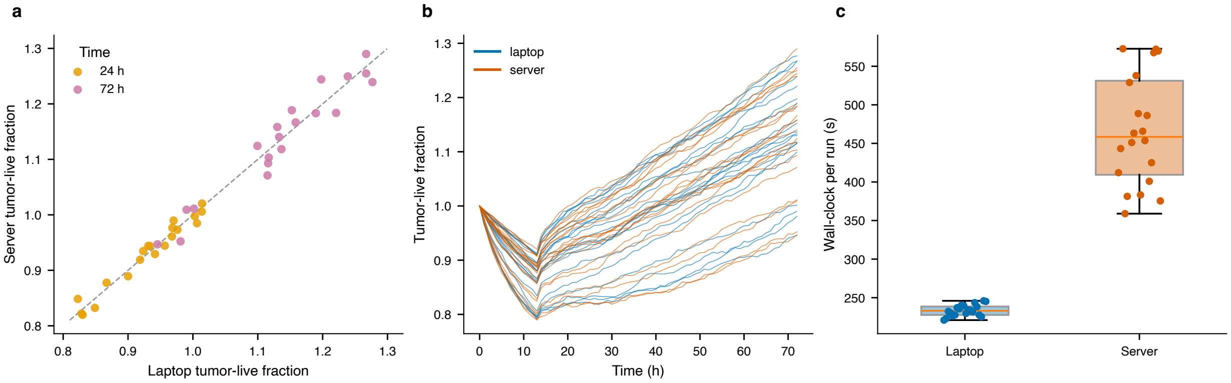


**Supplementary Figure 16.** Cross-machine reproducibility of tumor-burden simulations. Twenty Keren patient 8 runs, 10 configurations under two model seeds each, were run on a laptop and repeated with the same seeds on a server. (a) Paired normalized live tumor counts at 24 and 72 h, with identity marked. (b) Trajectories for the 20 laptop runs (blue) and 20 server runs (orange). (c) Wall time per run. Boxes show medians and quartiles, whiskers extend to 1.5 interquartile ranges, and points show runs.

### Supplementary Tables

#### Supplementary Table 1. Coverage of source measurements by replicate intervals

Coverage is the percentage of eligible region-by-feature measurements inside the 2.5th to 97.5th percentile interval of the region’s 30 replicates. Eligibility requires a finite source value and finite values in all replicates. Entries give coverage and the number covered out of the number eligible. Percentiles give the median source mid-rank percentile across eligible measurements.

| Feature family | Keren coverage (%) | Meyer coverage (%) | Keren source percentile | Meyer source percentile |
| --- | --- | --- | --- | --- |
| Cell-type proportions | 96.2 (231/240) | 98.0 (2647/2700) | 50.0 | 50.0 |
| Pair fractions | 45.8 (385/840) | 61.5 (5816/9450) | 50.0 | 50.0 |

| Feature family | Keren coverage (%) | Meyer coverage (%) | Keren source percentile | Meyer source percentile |
| --- | --- | --- | --- | --- |
| 10-nearest-neighbor composition | 43.8 (594/1356) | 57.9 (8523/14712) | 50.0 | 50.0 |
| Cross-type $L$ at 10 µm | 45.6 (335/735) | 59.1 (4400/7445) | 53.3 | 70.0 |
| Cross-type $L$ at 20 µm | 43.8 (322/735) | 56.9 (4167/7325) | 75.0 | 75.0 |
| Cross-type $L$ at 30 µm | 45.7 (333/729) | 59.0 (4249/7198) | 73.3 | 70.0 |
| Cross-type $L$ at 40 µm | 49.0 (351/717) | 62.5 (4417/7066) | 70.0 | 66.7 |
| Cross-type $L$ at 60 µm | 54.9 (383/697) | 69.1 (4713/6823) | 66.7 | 60.0 |
| Cross-type $L$ at 80 µm | 61.4 (417/679) | 74.4 (4883/6563) | 66.7 | 56.7 |

Coverage summarizes reproduction of observed spatial measurements, rather than biological variation across sampled tumor regions. Region-by-feature measurements are correlated, so pooled binomial tests and confidence intervals are omitted.

#### Supplementary Table 2. Preservation of differences between Meyer cores

Summaries use 211 patients with at least two retained core squares, comprising 271 pairs. Pair-level quantities were averaged within each patient before cohort summaries. Local features comprise pair fractions and 10-nearest-neighbor composition. Larger-scale features comprise cross-type $L$ at 40 to 80 µm. Extended Method 2 defines the ensemble-centroid distance.

| Quantity | Local | Larger-scale |
| --- | --- | --- |
| Median ensemble-centroid/source distance ratio | 0.91 | 0.65 |
| Slope of centroid distance on source distance through the origin | 0.76 | 0.60 |
| Source versus centroid distance, Spearman $\rho$ | 0.67 | 0.59 |
| Median separation probability | 0.97 | 0.79 |

| Quantity | Local | Larger-scale |
| --- | --- | --- |
| Source distance versus separation, Spearman $\rho$ | 0.01 | -0.15 |
| Source distance versus separation, partial $\rho$ given replicate spread | 0.26 | 0.33 |
| Composition distance versus source distance, Spearman $\rho$ | 0.34 | -0.07 |
| Source versus centroid distance, partial $\rho$ given composition distance | 0.63 | 0.63 |

#### Supplementary Table 3. Density-aware pipeline wall-clock time

Measurements used one worker on an Apple M2 Pro running macOS 15, a two-dimensional slab, the adaptive generation strategy and cooling rate 0.9999. Synthetic sources were Potts-labeled packings matched on the size-scaled graph with a fixed factor of 1.5; the Keren row used patient 24’s full field and the size-scaled graph with the factor learned from that field. The density model was fitted once per source region, and each replicate used a newly sampled layout from that model, including position refinement. Synthetic rows report means and standard deviations (SD) over two seeds. Cell counts are generated counts, averaged across synthetic seeds and rounded. Windows are square side lengths. The Keren row reports one measurement and therefore has no dispersion estimate.

| Source | Cells | Window (µm) | Density fit (s) | Replicate (s) | Total (s) |
| --- | --- | --- | --- | --- | --- |
| Synthetic | 259 | 187 | 3.18 ± 2.61 | 1.06 ± 0.02 | 4.25 ± 2.63 |
| Synthetic | 507 | 264 | 7.54 ± 0.39 | 1.42 ± 0.03 | 8.96 ± 0.37 |
| Synthetic | 1,004 | 374 | 11.37 ± 0.22 | 2.13 ± 0.11 | 13.51 ± 0.33 |
| Synthetic | 1,892 | 529 | 20.40 ± 1.16 | 3.89 ± 0.43 | 24.29 ± 0.74 |
| Keren patient 24 | 4,599 | 798.72 | 38.82 | 14.17 | 52.98 |

The replicate column gives the time required for each additional replicate. Fitting times for the smallest synthetic source varied across the two seeds. The separate stage-scaling benchmark used the uniform scaffold without a density model, so its fitted exponents do not estimate the cost of density-aware generation.

#### Supplementary Table 4. Annealing schedule on two Keren full fields

Each field was generated through the full density-aware path at four cooling rates. Two replicates per field, each with its own layout and packing, were annealed at every rate; a replicate’s layout, packing and position refinement were identical across cooling rates, so only the annealing differed. Final cost, divergence, and annealing time report means and standard deviations (SD) across two replicates. Final cost is the annealer’s objective (Eq. 2: edge-count, neighbor-count, multi-scale composition and size-compatibility terms) in millions of cost units. Cooling steps were calculated as $\lceil \log(0.1/100)/\log(c) \rceil$, where $c$ was the cooling factor. These counts describe the geometric schedule, rather than recorded iteration traces. Divergence averages relative pair-fraction errors equally across type pairs on the learned size-scaled graph, so lower cost need not produce lower divergence.

| Patient (cells) | Cooling rate | Cooling steps | Final cost ($\times 10^6$) | Divergence | Annealing time (s) |
| --- | --- | --- | --- | --- | --- |
| 1 (4,906) | 0.999 | 6,905 | 2.251 ± 0.334 | 0.352 ± 0.012 | 0.36 ± 0.01 |
| 1 (4,906) | 0.9995 | 13,813 | 1.948 ± 0.274 | 0.354 ± 0.007 | 0.66 ± 0.005 |
| 1 (4,906) | 0.9999 | 69,075 | 1.510 ± 0.175 | 0.296 ± 0.024 | 3.39 ± 0.22 |
| 1 (4,906) | 0.99995 | 138,152 | 1.424 ± 0.166 | 0.272 ± 0.031 | 6.38 ± 0.08 |
| 3 (6,013) | 0.999 | 6,905 | 4.459 ± 0.001 | 0.278 ± 0.020 | 0.36 ± 0.01 |
| 3 (6,013) | 0.9995 | 13,813 | 3.777 ± 0.057 | 0.231 ± 0.006 | 0.73 ± 0.04 |
| 3 (6,013) | 0.9999 | 69,075 | 2.523 ± 0.015 | 0.170 ± 0.004 | 3.31 ± 0.18 |
| 3 (6,013) | 0.99995 | 138,152 | 2.217 ± 0.066 | 0.166 ± 0.007 | 6.55 ± 0.17 |

A separate restart comparison generated three replicates per field with one or three annealing runs, keeping the lowest-cost labeling. The same replicate seeds were used for both run counts, so layouts and packings were identical and only the annealing differed. Divergence values report mean ± SD across the three replicates, and wall-clock values report elapsed time per replicate for the whole generation path.

#### Supplementary Table 5. Source specificity under patient-label permutation

Matched features comprise cell-type proportions and pair fractions on the learned graph. Held-out features comprise 10-nearest-neighbor composition and cross-type $L$ at 10 to 80 µm. Distances use features standardized over pooled source regions and replicates, separately within each cohort. These spaces and their standardization differ from the composition-excluded comparison in main-text Fig. 2c.

| Cohort | Feature space | Median own-source distance | Median other-patient distance | Regions closer to own source (%) | Permutation $p$ |
|---|---|---|---|---|---|
| Keren | Matched | 4.37 | 7.47 | 67.5 | 0.001 |
| Keren | Held-out | 12.68 | 18.67 | 82.5 | 0.001 |
| Meyer | Matched | 2.55 | 5.53 | 81.8 | 0.001 |
| Meyer | Held-out | 10.72 | 16.24 | 84.2 | 0.001 |

The region percentage compares each region’s median own-source distance with its median other-patient distance. One-sided tests used 1,000 patient-block permutations without adjustment for multiple comparisons.

### Extended Methods

#### Extended Method 1. Synthetic reference processes

Potts labels were sampled on the 20 µm graph with coupling constants of 0.5, 1.5, and −1. The energy of a labeling equaled the negative of the coupling constant times the number of same-type edges. Thirty sweeps of label swaps preserved type counts, and a swap that raised the energy by $\Delta E$ was accepted with probability $\exp(-\Delta E)$.

The segregated process assigned type A to cells inside a central disc whose area equaled the nominal A fraction of the window. Cells outside the disc received type B or C in proportion to their nominal abundances. Each label was then independently redrawn with probability 0.05. The gradient process increased the probability of type A linearly from zero at the left boundary to twice its nominal proportion at the right boundary, capped at 1. Other cells received type B or C in proportion to their nominal abundances.

#### Extended Method 2. Differences between cores of the same patient

For each pair of cores from one patient, the ensemble-centroid distance was the Euclidean distance between the mean feature vectors of the two replicate ensembles. Partial Spearman correlations removed the linear association of the ranked variables with ranked median within-ensemble distance or with ranked source composition distance. Partial-correlation tests used a $t$ approximation with $n - 3$ degrees of freedom. Tests were two-sided and unadjusted.

#### Extended Method 3. Survival models

Cox models adjusted for age as a continuous covariate and for grade, pT, pN, and pM as categorical covariates. Models were fitted by `statsmodels` proportional hazards regression with Breslow handling of tied event times. Kaplan–Meier curves and log-rank tests included every patient with a recorded follow-up time and event status for the endpoint: 163 patients for disease-free survival and 208 for overall survival.

#### Extended Method 4. Density fitting, layout sampling, and label assignment

Apart from the annealing schedule given in Methods, density fitting, layout sampling, and label assignment used the default settings of tissueGenerator 0.2.0 with the adaptive strategy. The archived source code specifies each procedure[1].

##### First-shell graph factor

The interaction factor was estimated from the pair-correlation function of planar center distances divided by summed radii. The function used bins of width 0.05 up to a normalized distance of 2.2, translation edge correction, and Gaussian smoothing of width 0.1. The factor was the first minimum after the first peak, provided that this minimum lay between 1.0 and 2.1. A supported shell also required at least 50 cells, a smoothed peak of at least 1.2, and a minimum at least 15% below that peak. The peak-to-minimum contrast also had to exceed four Poisson standard errors. Sources without a supported shell used a factor of 1.5.

##### Weights of the spatial terms

For scale $k$, let $S_k$ denote the squared count error of a shuffled initial labeling, $m_k$ its mean expected bin count, and $M$ the number of scales. Let $B$ denote the squared edge-count error of the same labeling. Internal weights were $w_k = BM/(S_k/m_k)$, and the effective coefficients in main-text Eq. 2 were

$$\lambda_k = \frac{w_k}{Mm_k} = \frac{B}{S_k}. \tag{S1}$$

Each spatial term therefore equaled $B$ on the calibration labeling. When the edge error or any spatial error was zero, the internal weights were the squared mean degree of the graph, with the same normalization by $Mm_k$.

#### Extended Method 5. Position refinement

Refinement compared counts of planar radius-normalized pair distances in bins of width 0.05 up to 3.5. Target counts $t_j$ for bin $j$ were the source pair counts scaled by the ratio of replicate to source cell counts. With replicate counts $h_j$, refinement minimized $\sum_j v_j(h_j - t_j)^2/(t_j + 5)$. The taper $v_j$ was 1 up to a normalized distance of 2 and declined along a smooth cubic to 0 at 3.5. Refinement stopped after 20 sweeps or when a sweep improved the objective by less than 0.1%.

#### Extended Method 6. Meyer cohort processing

The deposited object[2] records coordinates and areas in pixels. We used 1 µm per pixel, consistent with the median image width of 709 pixels and the reported core diameters of 0.6 to 0.8 mm. Equivalent radii were $\sqrt{\text{area}/\pi}$.

The 20 combined metaclusters were mapped to six types. The 11 tumor subclusters became Tumor. CD8 T cells and B cells kept their labels, and CD4 T cells became other T. Monocytes, neutrophils, and HLA-DR-high cells became Myeloid. Endothelial and stromal cells became Stroma. Immune-low cells were excluded.

#### Extended Method 7. Negative controls and feature deviations

The random-placement and shuffled-label controls were compared in six feature spaces. Three were the 6 cell-type proportions, the 21 pair fractions on the learned size-scaled graph, and the 36 entries of 10-nearest-neighbor composition. The other three were pair fractions with neighbor composition (57 features), the combined small-scale space (63 features), and cross-type $L$ at 40 to 80 µm (63 features).

For feature $j$ and region $r$, the signed deviation was the mean of $j$ over the region’s 30 replicates minus the region’s value, divided by the standard deviation of $j$ across source regions. A region was excluded for feature $j$ when any cell type in $j$ had fewer than 20 cells in that region. Features were ranked by the median absolute deviation over regions, and Fig. 3f, g show the five largest per cohort. Replicate spread was the standard deviation of $j$ across a region’s replicates, in the same units.

#### Extended Method 8. Patient selection

For representative cases, the biomarker score was the mixing score in Keren. In Meyer, it was the bystanding-to-infiltrating ratio of each patient’s largest retained square, compared within the inflamed or excluded group.

For the tumor–immune simulations, each group contributed its lowest, median, and highest patient by the group’s defining quantity. Keren mixed and compartmentalized patients were ordered by published mixing score, and Keren cold patients by immune cell count. Meyer inflamed and excluded samples were ordered by bystanding-to-infiltrating ratio, and Meyer cold samples by the combined bystanding and infiltrating CD8 T cell count. Cold groups had no CD8 T cell or myeloid threshold because every Keren cold patient had fewer than 30 CD8 T cells. Keren cold patients 24 and 15 and Meyer cold sample 4 contained no CD8 T cells, so their simulations started without effector T cells.

#### Extended Method 9. Spatial biomarker definitions

Keren segmentation contacts were read from the label images with a gray-level co-occurrence matrix at a two-pixel offset. This offset bridged the one-pixel background between touching cells. Immune types comprised

CD8 T, other T, B, and Myeloid cells. The mixing score defined in Methods, computed from these contacts, reproduced all 40 published classes. Its denominator follows the main-text definition of the source paper[3].

For the Meyer groups, the published text gives a bystanding-to-infiltrating ratio threshold of 8[4], whereas the deposited analysis code uses 10. Both thresholds gave identical assignments for all 215 patients.

#### Extended Method 10. Tumor–immune simulation runs

Regime C used the 30 replicates of each selected region from the source-specificity analysis. Uniform placement in regime A imposed no separation constraint between cells. The tumor-contact fraction was zero when no live effector T cells remained and undefined when no live tumor cells remained.
